# Ribosomal protein genes reinforce their own transcription through their nascent RNA

**DOI:** 10.64898/2026.12.01.770449

**Authors:** Kevin Sabath, Matúš Vojtek, Filip Nemčko, Matthias K. Vorländer, Giovanna Weykopf, Michaela Pagani, Katharina Bergauer, Laura Fin, Clemens Plaschka, Alexander Stark

**Author notes:** These authors contributed equally (Kevin Sabath, Matúš Vojtek, Filip Nemčko).

## Abstract

Ribosomal protein genes are driven by TCT promoters, where transcription initiates with a cytosine followed by pyrimidines. These nucleotides also form the characteristic 5’ terminal oligopyrimidine (5’ TOP) tract of the mRNA, long studied for its role in translation control. Nevertheless, how TCT promoters are specifically regulated has remained unclear. Here, we identify PPRC1 as a coactivator that recognizes nascent 5’ TOP mRNA alongside the nuclear cap-binding complex (CBC) to activate transcription of ribosomal protein genes in mammals. A degron-based genetic screen establishes PPRC1 as required for TCT-driven expression, and PPRC1 is enriched at TCT promoters genome-wide, dependent on nascent RNA. A 2.6 Å cryo-EM structure of the C-terminal region of PPRC1 bound to CBC and 5’ TOP RNA reveals contacts with both CBC subunits and base-specific recognition of the initiating +1 cytosine and of positions +3 and +4. Distinct PPRC1 domains engage HCFC1 and the ATAC acetyltransferase subunit KAT2A to stimulate transcription. Replacing the promoter’s initiating cytosine with adenine abolishes PPRC1 dependence and suppresses ribosomal protein gene expression, and mutating PPRC1’s 5’ TOP-recognition interfaces impairs cell growth. The 5’ TOP element therefore acts twice on its own genes: in the cytoplasm, it controls translation, and in the nucleus, it reinforces cis-acting transcription at TCT promoters.

See also the preprint Sur et al., bioRxiv 2026 by the Taipale group for PPRC1’s role in cancer.

## Introduction

Ribosomal protein genes (RPGs) are among the most heavily transcribed genes in a growing cell. The ribosomes they build set the cell’s growth rate; their output matches nutrient supply and is deregulated in cancer and ribosomopathies^1,2^. In flies and mammals, nearly all RPGs are driven by promoters of a single class, defined by the TCT motif. The TCT motif encompasses the transcription start site, which begins with a cytosine and continues through a tract of pyrimidines^3,4^. These first nucleotides of the mRNA form the 5’ terminal oligopyrimidine (5’ TOP) element, which couples RPG translation to mTORC1 signalling^5,6^. The TCT motif therefore acts as a DNA element in the nucleus and encodes a functional RNA element in the cytoplasm, and RPG output is controlled at the levels of transcription and translation, respectively.

Translational control through the 5’ TOP element is well understood^5,6^, but the transcriptional layer is not. The only factor known to distinguish TCT transcription is *D. melanogaster* TRF2, which replaces TBP at these promoters in flies^7^. The coactivators and regulatory mechanisms that set RPG output at the promoter are otherwise unidentified.

Two obstacles have kept these factors unknown. First, candidates acting at promoters of housekeeping genes like RPGs are likely essential, so conventional loss-of-function genetics would report cell viability defects before a transcriptional defect. Second, traditional reporter systems for loss-of-function approaches rely on the turnover of reporter mRNAs and/or proteins^8^, which is far slower than transcription, such that perturbations and readout take days, precluding the separation of cause from consequence.

To overcome these barriers, we made genetic perturbation and functional readout operate on the same timescale as transcription. We developed a rapid degron-based genetic screening platform by combining haploid genetics^9,10^, proteome-scale intron tagging^11,12^, and mini auxin-inducible degron (mAID)-mediated degradation^13^ with a rapidly inducible reporter. Screening a TCT and a non-TCT promoter in parallel, we found that the coactivator PPRC1 and the cap-binding complex (CBC) were required at the TCT promoter. PPRC1 is recruited to TCT promoters through nascent transcripts, reading the cap and the first nucleotides with the CBC, specifically requiring a cytosine at position +1. Once bound, PPRC1 recruits the coactivators HCFC1 and ATAC, establishing a positive feedback loop in which a single nucleotide’s identity reinforces transcription of the gene that produced it. The 5’ TOP element therefore acts twice on its own genes: in the cytoplasm it couples their translation to growth signalling, and in the nucleus it reinforces their transcription in cis.

## Results

### Intein-based selection enables proteome-scale degron tagging

Acute depletion requires a degron fused to each protein of interest, and knocking a degron into every gene individually is not feasible at genome scale. We therefore delivered an mAID degron tag by random lentiviral integration into introns^11^. The degron sequence is spliced into the mature mRNA as an artificial exon and appears as an internal tag in the resulting protein (**Fig. 1a**).

**Fig. 1:**
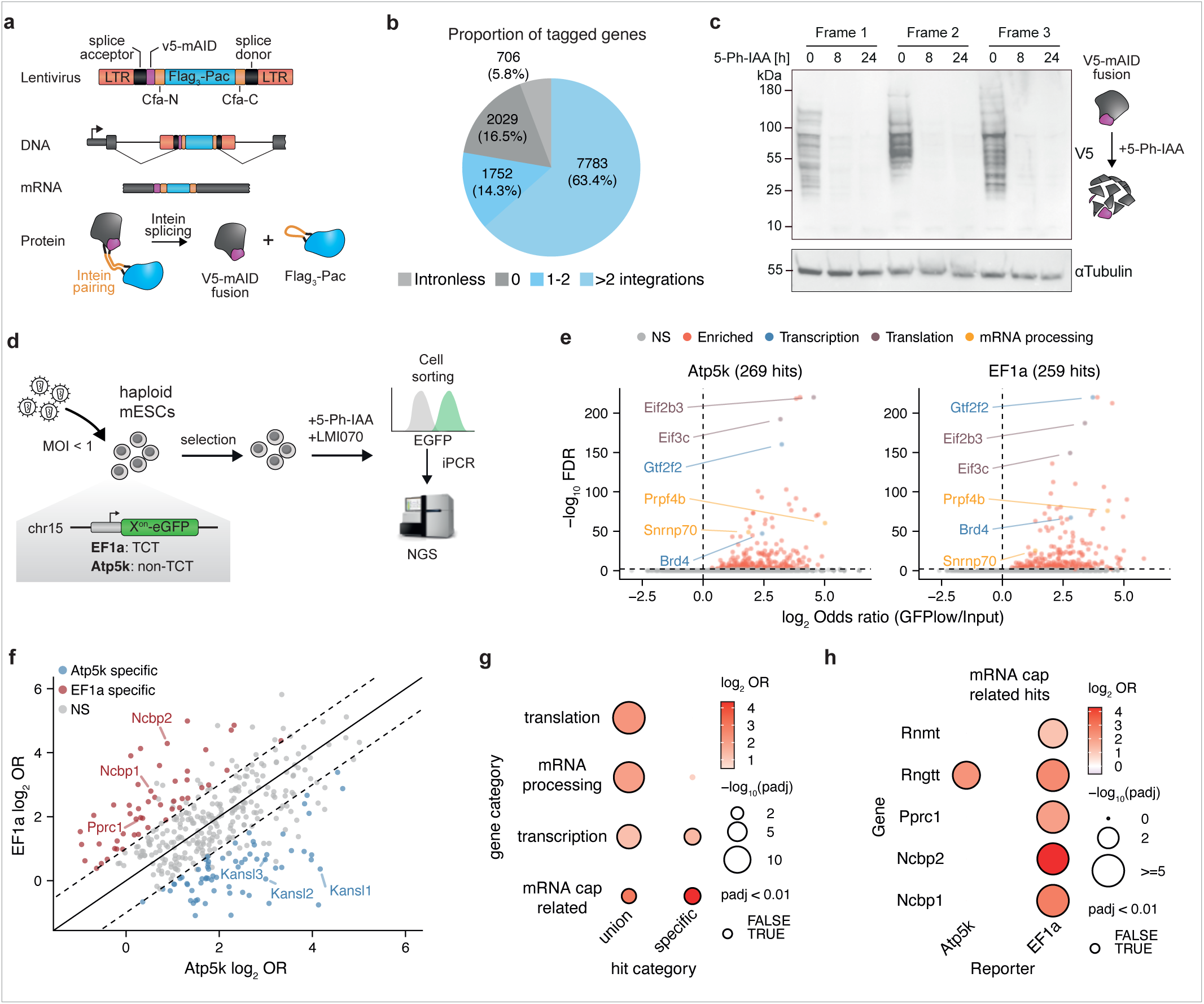
Degron-based functional screening identifies PPRC1 as a regulator of a TCT-containing promoter. **(a)** Schematic of endogenous gene tagging using a lentiviral construct consisting of splice acceptor and donor sequences, a V5-mAID tag, FLAG-puromycin acetyltransferase (PAC), and Cfa inteins. Intronic in-frame integrations fuse V5-mAID-CfaN-PAC-CfaC with an endogenous protein through mRNA splicing and translation. Cis intein splicing separates FLAG-PAC from the rest of the endogenous protein, which remains fused to the V5-mAID. Out-of-frame integration does not yield PAC or V5-mAID fusion proteins. **(b)** Percentage of expressed protein-coding genes in mESCs with and without in-frame integrations determined by iPCR-NGS after transduction of mESCs across all samples. **(c)** Western blot of lysates from mESCs stably transduced with reading-frame-specific vectors from (a) before (0 h) and after 8 or 24 h of 5-Ph-IAA treatment, probed with anti-V5 and anti-αTubulin antibodies. **(d)** Schematic of degron-based genetic screening. Haploid mESCs carrying an Atp5k- or EF1a-driven X^on^-eGFP were transduced with lentiviruses carrying V5-mAID from (a) and selected with puromycin. Depletion of mAID-fused proteins was induced with 5-Ph-IAA for 3 h prior to reporter induction with LMI070. GFPlow cells were sorted and the identity of the integrations was determined by iPCR-NGS. **(e)** Gene enrichment in GFPlow versus Input populations for Atp5k and EF1a screens. Genes with a false discovery rate (FDR) < 0.01 are highlighted in red. Selected genes involved in transcription, mRNA processing and translation are highlighted. **(f)** Comparison of gene enrichments between Atp5k and EF1a screens. Only genes significantly enriched in at least one screen are shown. Genes with a promoter-specific enrichment (abs(ratio of log2 ORs) ≥ 1 & FDR < 0.1) are highlighted in blue and red. **(g)** Enrichment of selected gene categories among all or promoter-specific hits. **(h)** Enrichment of mRNA cap-related genes from (g) in Atp5k and EF1a screens from (e).

The vector contains splice acceptor and donor sequences flanking V5-mAID and a promoter- and start-codon-less selection cassette consisting of FLAG-tagged puromycin N-acetyltransferase (PAC) flanked by Cfa inteins, a protein element that excises itself after translation and joins the flanking sequences^14,15^. Because PAC lacks a promoter and a translation start codon, its expression depends strictly on in-frame integration, so puromycin selection is itself the in-frame filter rather than a separate step. We refer to this as Selection of In-Frame Tags (SIFT). Intein splicing removes the selection cassette from the tagged protein, leaving only the V5-mAID degron tag fused to the endogenous sequence (**Fig. 1a and S1a**). Thus, selection acts at the protein level, with the selection cassette physically separated from the tagged protein, allowing us to place a degron in proteins whose function must remain intact.

To achieve near-complete protein depletion, we used haploid mouse embryonic stem cells (mESCs, **Fig. S2a**), so that one integration event captures the entire protein pool in the respective cell^16^. These cells express the auxin receptor OsTIR1(F74G)^13^, which degrades mAID-tagged proteins upon addition of the auxin analogue 5-Ph-IAA. Additionally, these cells harbour a recombinase-mediated cassette exchange landing pad on chromosome 15 for integration of reporter genes^17^.

To compare SIFT with a classical gene-trap cassette, we analysed integration sites after low multiplicity of infection (MOI) lentiviral transduction to obtain one integration per cell by inverse PCR (iPCR) and next-generation sequencing (NGS) and found a 6- to 11-fold increase in in-frame integrations across the three reading frames (**Fig. S1b, c**). Pooling transductions across all frames, we detected at least one in-frame integration in up to 77% of protein-coding genes expressed in mESCs and at least three in-frame integrations in over 60% (**Fig. 1b**); a further 5.8% are intronless and inaccessible to this strategy.

To assess V5-mAID fusion, intein-mediated PAC excision, and auxin-induced depletion, we performed western blot analysis of transduced mESCs. After puromycin selection for each reading frame, V5 was detected from 20 to 200 kDa, consistent with the tagging of many different endogenous proteins, one tagged protein per cell due to the low MOI. The V5 signal was strongly reduced by 8 hours and largely lost by 24 hours of 5-Ph-IAA treatment (**Fig. 1c**). Moreover, the FLAG-tag was detected predominantly at ∼40 kDa, the size of the excised intein-PAC cassette, and was unaffected by 5-Ph-IAA (**Fig. S1a**), confirming both its excision from the tagged proteins and that degradation is directed by the mAID tag rather than the selection marker. Together, the integration site analysis and western blot results demonstrate that SIFT efficiently tags endogenous proteins at genome scale and renders them susceptible to rapid, auxin-inducible depletion.

### Capping factors and PPRC1 are required specifically at a TCT promoter

Depleting proteins quickly is only useful if the readout is equally fast. Because loss of fluorescent reporters is limited by protein turnover, we measured production rather than decay, using the X^on^ system, in which enhanced green fluorescent protein (eGFP) is produced only in the presence of the small molecule LMI070 through conditional mRNA splicing, without altering mRNA production^18^ (**Fig. S1d**). Compared with a destabilized mNeonGreen reporter, X^on^-eGFP had a higher dynamic range and a significantly faster response time (**Fig. S1e-g**).

Using recombinase-mediated cassette exchange, we integrated single-copy X^on^-eGFP reporters at a neutral locus on chromosome 15 (ref. ^17^), driven by either the TCT-type promoter of EF1a (a 5’ TOP gene) or the non-TCT promoter of Atp5k (**Fig. 1d**). Importantly, depleting general transcription, RNA-processing, or translation factors would reduce expression for both promoters, so only genes that behave differently between the screens reflect promoter-type-specific functional requirement. We transduced each cell line in duplicate at a low MOI (<1) in separate batches (one per reading frame and replicate), so most cells carry a single tagged gene, and selected for in-frame integrations with puromycin. After 3 h of 5-Ph-IAA pre-treatment, we induced eGFP with LMI070 in the continued presence of 5-Ph-IAA, sorted cells with the lowest 1–3% of eGFP signal (GFPlow) 21 h later, and mapped integration sites in GFPlow and input populations by iPCR-NGS (**Fig. 1d**). Because transcription is switched on only after the tagged protein has been degraded, eGFP reports new synthesis rather than decay of a pre-existing eGFP pool, allowing a transcriptional defect to be scored within hours. Depleting a protein required for promoter function should reduce the eGFP signal and thus leave integrations within the respective gene locus over-represented among GFPlow cells.

Integration counts per gene correlated well between replicates (PCC between two replicates for each frame; 0.75-0.93) (**Fig. S2b**). We identified 269 and 259 protein-coding genes enriched in the GFPlow population for the Atp5k and EF1a promoters, respectively (FDR < 0.01; see Methods, **Fig. 1e and Table S1**).

As expected, the two screens shared many hits (**Fig. 1f**) and these were associated with transcription, RNA processing, and translation (**Fig. 1g**). In contrast, the 116 promoter-specific hits (FDR <0.1 & abs(log(OR)) >= 1; **Fig. 1f and Table S1**) related to transcription and to the mRNA cap (**Fig. 1g**). For example, the transcription-related NSL complex members were specifically enriched in the Atp5k promoter screen, while the two subunits of the mRNA cap-binding complex (CBC, comprising NCBP1 and NCBP2) were specifically enriched in the EF1a promoter screen (**Fig. 1f-h**). The EF1a screen also identified PPRC1 (peroxisome proliferator-activated receptor gamma coactivator-related protein 1), a PGC-1 family transcriptional coactivator known to act on NRF-1-dependent transcription^19,20^ but with no described promoter-class specificity. PPRC1 is essential in nearly all lines tested, broadly conserved, and retains the C-terminal motif through which its paralogs bind the CBC^21^. Together, these independently recovered TCT-specific hits converge on the mRNA cap-related process (**Fig. 1h**).

Although the mRNA cap is universal to all Pol II transcripts, these findings pointed to an unexpected specificity linking mRNA cap-related factors to TCT promoter identity and prompted us to ask whether PPRC1 acts specifically at TCT promoters.

### PPRC1 is required for transcription of ribosomal protein genes

To test whether PPRC1 is required for transcription itself, and how far that requirement extends across the TCT class, we depleted it acutely and measured nascent transcription genome-wide. We tagged both alleles of endogenous PPRC1 with V5-mAID in diploid mESCs expressing wild type OsTIR1^22^. After 3 h of auxin (IAA) treatment, PPRC1 was reduced to approximately 20% of parental levels in two independent clones (**Fig. S3a, b and Table S3**). In a competitive growth assay against wild type cells, PPRC1-depleted cells were progressively outcompeted over five days (**Fig. 2a**), consistent with PPRC1 being essential.

**Fig. 2:**
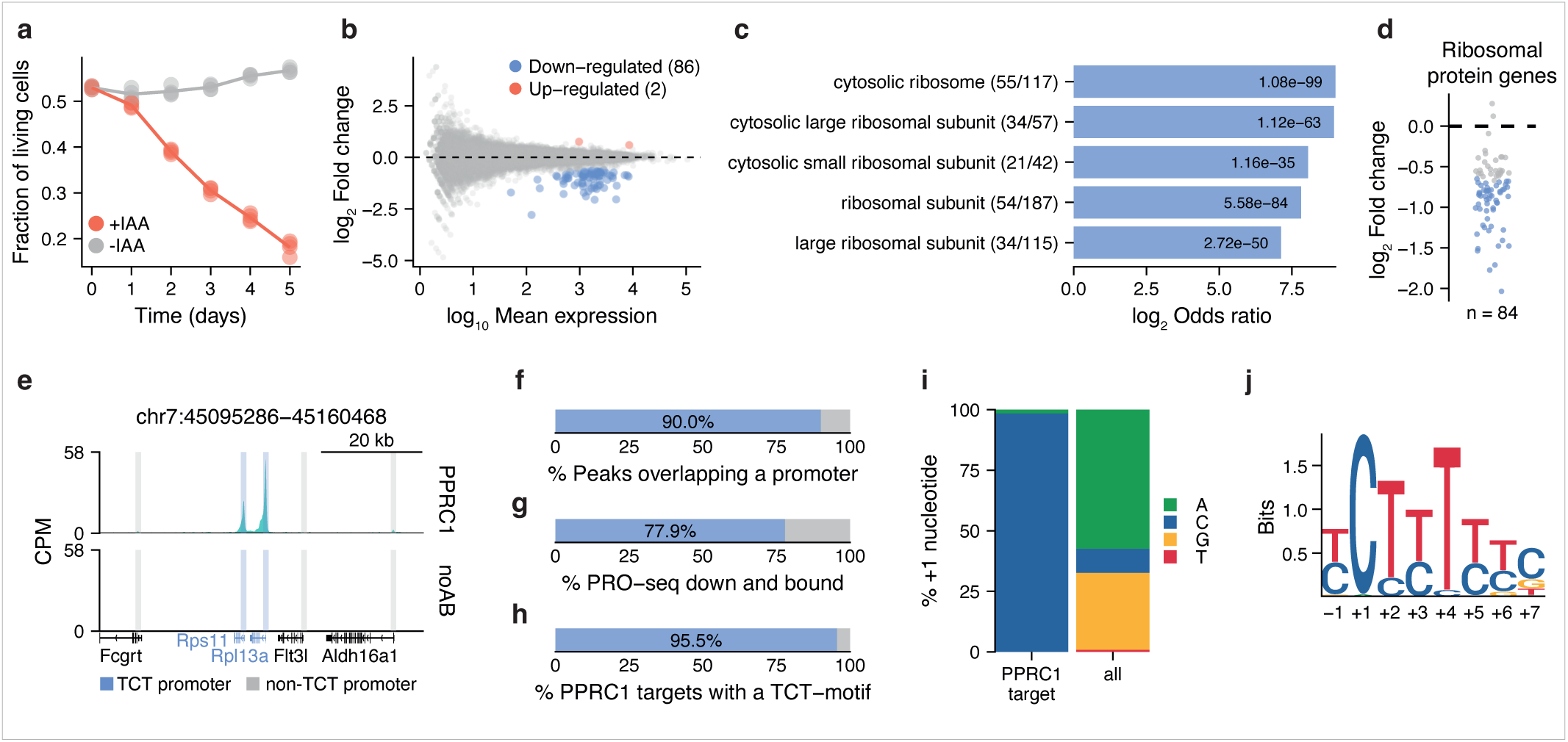
PPRC1 is a TCT-specific transcriptional activator. **(a)** Time-course analysis of cell viability, comparing cells with PPRC1 present (-IAA, grey) to those where PPRC1 is depleted (+IAA, red). Data are from three biological replicates. **(b)** MA plot of PRO-seq fold changes in transcription after 6 h of PPRC1 depletion. Significantly up- (red) and down-regulated (blue) genes are highlighted (FDR < 0.05, |FC| > 1.5). Data are from two biological replicates. **(c)** Top 5 enriched cellular component GO terms among PPRC1-dependent genes (FDR adjusted p-values are shown). **(d)** PRO-seq fold changes from (b) for ribosomal protein genes. **(e)** Genome browser view of PPRC1 ChIP-seq and control signal (noAB) across the Rps11 and Rpl13a locus. TCT (blue) and non-TCT (grey) promoters are highlighted. **(f)** Proportion of PPRC1 ChIP-seq peaks overlapping promoters. **(g)** Proportion of TSSs of down-regulated genes from PRO-seq (b) overlapping high-confidence PPRC1 ChIP-seq peaks. **(h)** Proportion of PPRC1 targets overlapping a TCT-motif. **(i)** Proportion of the +1 nucleotide identity at PPRC1 target genes and at all genes for a reference. **(j)** Sequence motif present at the TSS of PPRC1 target genes.

Measuring nascent transcriptomic changes by PRO-seq 6 h after PPRC1 depletion revealed significant downregulation of 86 genes (**Fig. 2b and Fig. S3c and Table S2**), which were highly enriched for ribosome-related Gene Ontology (GO) categories, predominantly RPGs (**Fig. 2c**). Examined individually, almost every RPG was downregulated, most of them significantly (**Fig. 2d**). PPRC1 is therefore required for the transcription of RPGs, which are driven by TCT promoters^3,4^.

### PPRC1 occupies TCT promoters genome-wide

If PPRC1 directly regulates the transcription of RPGs, we would expect it to bind their TCT promoters. To test this, we mapped its genome-wide occupancy by ChIP-seq in the V5-tagged mESCs and identified 241 high-confidence PPRC1 peaks (**Fig. 2e, Fig. S3d, e and Table S2**). At the Rps11–Rpl13a locus for example, PPRC1 was present at both TCT-motif-containing RPG promoters and absent from the three neighbouring non-TCT promoters (**Fig. 2e**). Genome-wide, 90% of PPRC1 peaks overlapped a promoter (**Fig. 2f**), and 77.9% of the 86 PPRC1-dependent genes were strongly bound by PPRC1 (**Fig. 2b, g and Table S2**). PPRC1 therefore acts at the promoters of the genes it controls, and we refer to the genes that are both bound by and dependent on PPRC1 as PPRC1 targets.

Importantly, these genes carry the hallmarks of TCT promoters. The TCT motif was present at 95.5% of PPRC1 targets (**Fig. 2h**), and almost all initiated transcription from a cytosine, against a genome-wide background in which most genes initiate from a purine (**Fig. 2i**). A motif derived de novo from the transcription start sites of PPRC1 targets recovered the +1 cytosine within an uninterrupted pyrimidine run extending to +7 (**Fig. 2j**), the signature of TCT promoters and 5’ TOP mRNAs^3^.

Altogether, PPRC1 binds TCT-motif-containing promoters and is specifically required for transcription of downstream genes, including many RPGs. PPRC1 is thus a dedicated factor regulating transcription of TCT promoters with their unusual +1C initiation.

### Chromatin binding of PPRC1 depends on transcription and the nascent mRNA

Because PPRC1 lacks a DNA-binding domain but contains an RNA recognition motif (RRM), we hypothesized that PPRC1 is recruited to target promoters via RNA. Supporting this, the PPRC1 C-terminus had been known to contain a cap-binding-complex-binding motif (CBM) through which its paralogs PGC-1α and PGC-1β contact the CBC^21^. Furthermore, the degron screen had independently identified both CBC subunits alongside PPRC1 as preferentially required at the TCT promoter (**Fig. 1f**). We therefore asked whether PPRC1 occupancy depends on nascent mRNA rather than on promoter DNA.

We first evaluated PPRC1 and TFIID subunit TAF1 chromatin binding by ChIP-seq. A factor bound to the core promoter should be confined to a narrow region around the transcription start site (TSS), whereas one carried by the growing transcript could extend downstream. At Rpl3, PPRC1 signal peaked just downstream of the TSS and decayed over roughly 2 kb into the gene body, whereas TAF1, marking the pre-initiation complex, was confined to a sharp peak at the start site (**Fig. 3a**). Similarly, both profiles peak at the TSS across all PPRC1-target genes, but PPRC1 retains substantial signal to +2 kb where TAF1 has returned to baseline (**Fig. 3b and Fig. S4a**).

**Fig. 3:**
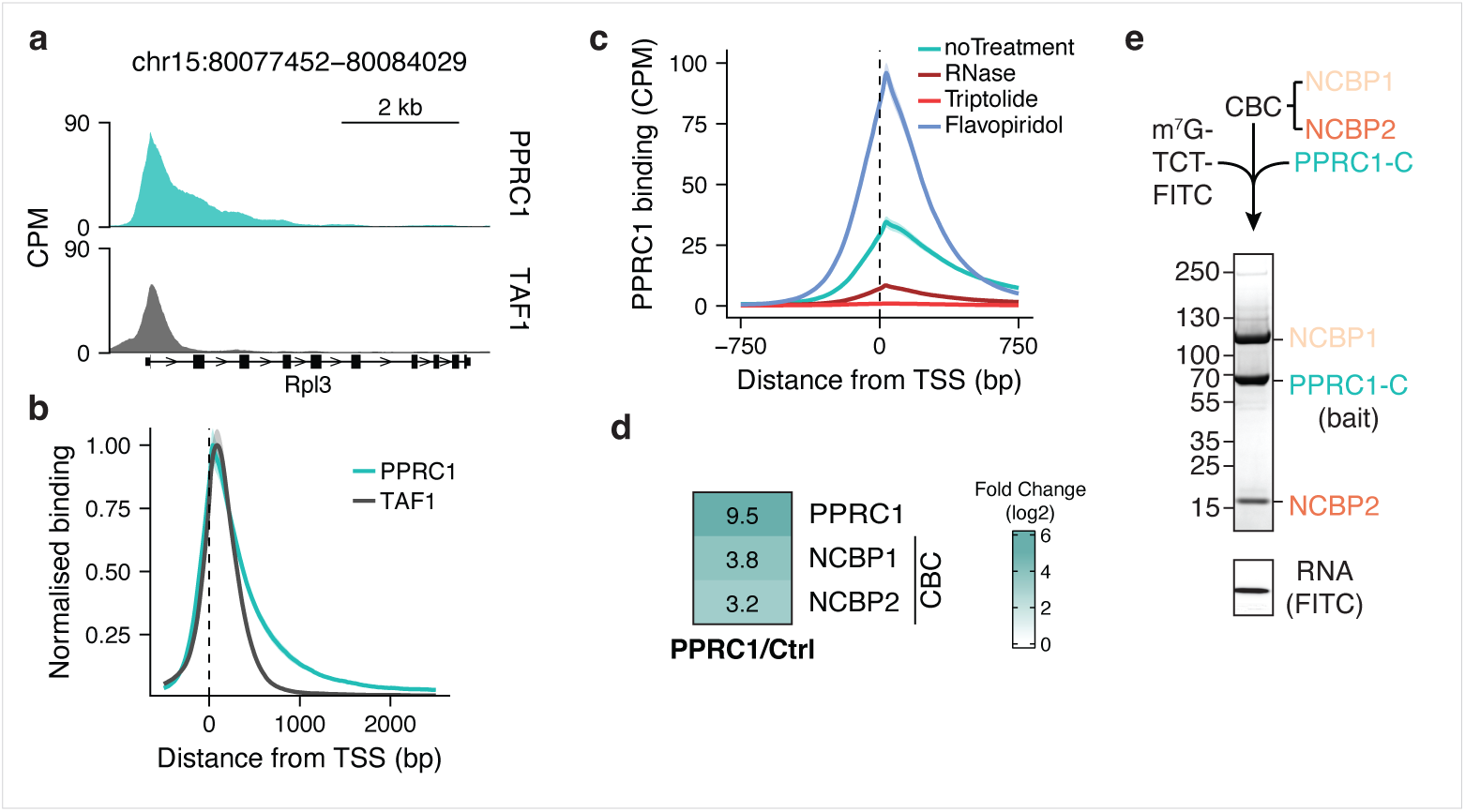
PPRC1 in complex with CBC is recognizing nascent mRNAs. **(a)** Genome browser view of PPRC1 and TAF1 ChIP-seq signal at the Rpl3 gene. **(b)** Metaplot of PPRC1 and TAF1 ChIP-seq signal at PPRC1 target genes. Data are from two biological replicates. **(c)** Metaplot of PPRC1 ChIP-seq signal after indicated treatment at PPRC1 target genes. **(d)** Heatmap of protein enrichment by IP-MS of wild type PPRC1 versus a control. PPRC1 and the CBC subunits are shown. Data are from three biological replicates. **(e)** Reconstitution of a recombinant PPRC1-CBC-TCT mRNA complex. SDS-PAGE analysis (Coomassie stain; top) of a representative *in vitro* protein pull-down is shown. FITC-labelled, capped RNA is detected by in-gel fluorescence (bottom).

To test if PPRC1 binding depends on transcription and/or the nascent RNA, we performed ChIP-seq under perturbed conditions. Blocking transcription initiation with triptolide strongly reduced PPRC1 at its target genes, as did degrading RNA with RNase A after crosslinking (**Fig. 3c and Fig. S4b**). In contrast, blocking pause-release with flavopiridol, which causes Pol II and short capped transcripts to accumulate downstream of promoters^23^, increased PPRC1 at target promoters (**Fig. 3c and Fig. S4b**). These combined results suggest that PPRC1 is recruited to TCT promoters via nascent mRNAs.

### CBC and PPRC1 together bind the capped TCT promoter-derived transcript

To investigate a potential interaction between PPRC1 and the CBC, we performed immunoprecipitation coupled to mass spectrometry (IP-MS) experiments using PPRC1. IP-MS of PPRC1 from mESCs recovered both CBC subunits (**Fig. 3d, Fig. S4c, d and Table S3**).

Guided by AlphaFold3 (AF3) predictions and prior work (ref. ^21,24^), we tested the physical interaction of PPRC1, CBC, and RNA *in vitro*. We incubated MBP-tagged PPRC1-C, comprising the RNA recognition motif (RRM) and CBM (residues 1497– 1644), with recombinant CBC (NCBP1 and NCBP2) and a synthetic, capped TCT-derived RNA based on the 5’ end of the Rps20 gene (m^7^G-cap-CUUUCUGAGC-AF488). A PPRC1-C pull-down recovered NCBP1, NCBP2, and the RNA, whereas MBP alone did not (**Fig. 3e and Fig. S4e**). These data support a model in which PPRC1 recruitment is mediated by nascent, capped, CBC-bound TCT promoter-derived mRNA.

### Structural basis of TCT mRNA recognition by CBC-PPRC1

To understand how PPRC1, together with the CBC, reads out TCT promoter-derived, capped mRNAs (TCT mRNA) on a molecular level, we determined a high-resolution cryo-EM structure of the reconstituted PPRC1-CBC-TCT mRNA complex at 2.6 Å resolution (**Fig. 4a, Fig. S5, Fig. S6a, b and Table S4**).

**Fig. 4:**
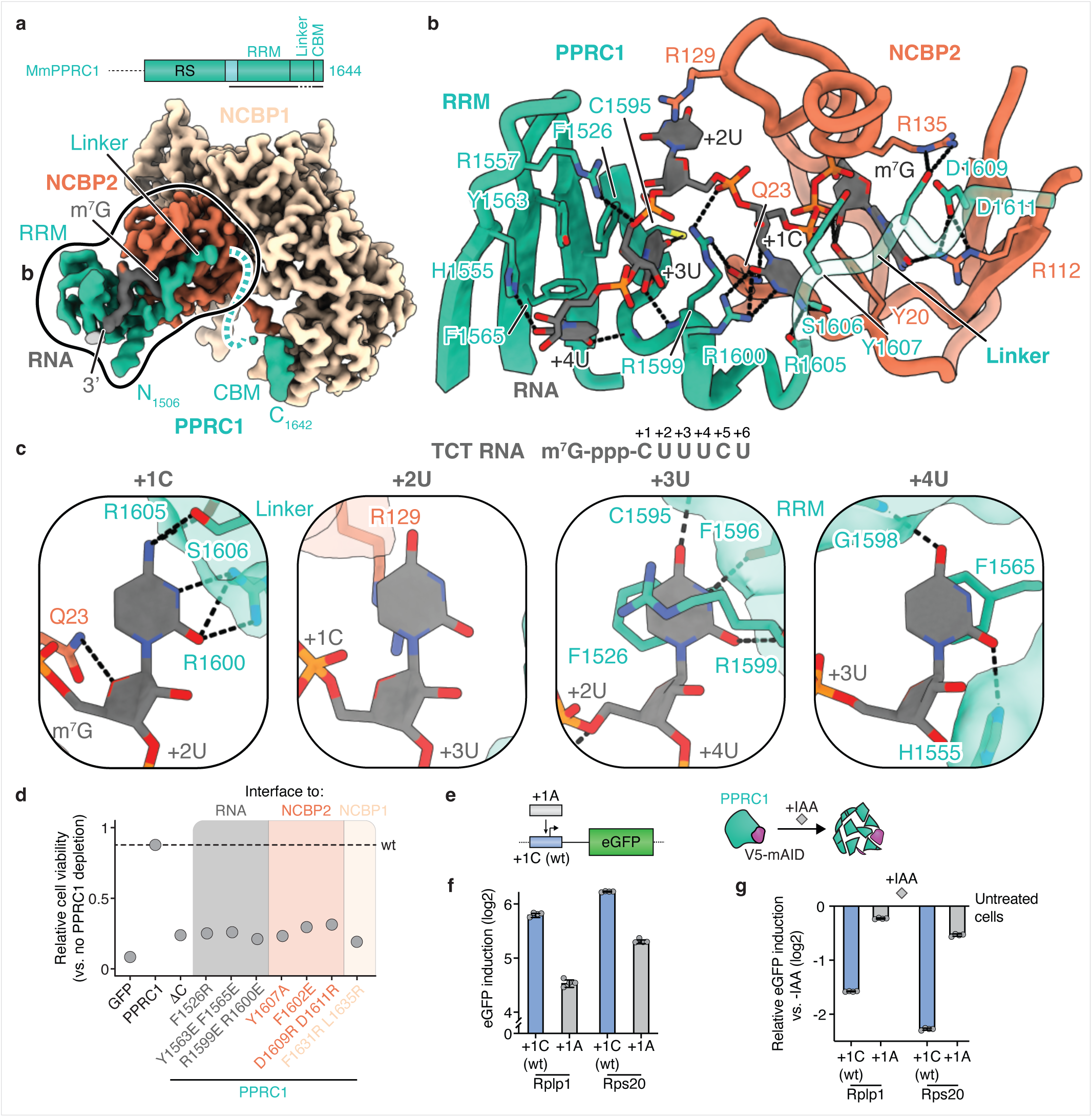
PPRC1 reads out the transcribed TCT motif in concert with the nuclear CBC. **(a)** Top: The domain organization of PPRC1 C-terminus: RS, arginine-serine-rich region; RRM, RNA recognition motif; CBM, cap binding complex binding motif. Regions included in the atomic model are indicated with a black line. Bottom: PPRC1-CBC-TCT mRNA cryo-EM density map coloured by subunit (PPRC1, green; NCBP1, light orange; NCBP2, orange; TCT mRNA, grey). PPRC1’s interaction with the mRNA/NCBP2 is highlighted by a black outline. **(b)** Details of the PPRC1-NCBP2-TCT mRNA interface. Regions that are not involved in binding are omitted for clarity. Side chains of key interface residues are shown. Colours are as defined in (a). **(c)** Details of the PPRC1-TCT mRNA nucleotide interfaces. Side chains of key residues are shown as sticks. **(d)** Relative viability of cells expressing the indicated PPRC1 rescue constructs. Results show the fraction of viable cells after 5 days of endogenous PPRC1 depletion, normalized to untreated controls for each cell line. **(e)** TCT reporter assays. In the PPRC1-mAID tagged cell line, reporter constructs expressing eGFP under the control of minimal active TCT promoters (+1C wild type or +1A mutant) were introduced. **(f)** Log2 fold induction of eGFP expression from the indicated TCT promoter constructs compared to control cells. Data are from four biological replicates. **(g)** Relative log2 fold change of eGFP induction of reporter constructs from (f) after rapid IAA-dependent depletion of PPRC1 compared to untreated cells (-IAA). Data are from four biological replicates.

In the structure, PPRC1 engages the CBC at two distinct sites and contacts the mRNA at a third, leaving the CBC itself conformationally unaltered relative to the capped-RNA-bound complex alone (r.m.s.d. 0.67 Å to PDB-ID 1H2T^25^; **Fig. S6c-e**). Reading from the N-terminus of the modelled region, the linker and RRM (residues 1506–1613) dock onto NCBP2 and together recognize the capped TCT mRNA (**Fig. 4b and Fig. S6f**), while the C-terminal α-helix (residues 1627–1642) binds the NCBP1 MIF4G domain (**Fig. S6g**), as predicted from PPRC1’s paralogs PGC-1α/β^21^.

Specifically, PPRC1 binds to NCBP2 via an evolutionarily conserved YxDxD peptide motif (residues 1607-1611). The aspartate residues (D1609, D1611) contribute to a hydrogen-bonding network around the m^7^G 5’ cap, while Y1607 blocks the +1 purine binding site on the NCBP2 surface (**Fig. 4a, b and Fig. S6h**). A composite pocket formed jointly by PPRC1 and NCBP2 engages the +1 and +2 nucleotides, and the RRM reads the +3 and +4 nucleotides (**Fig. 4c**).

### Sequence-specific recognition of TCT-derived mRNA by PPRC1

The +1, +3, and +4 nucleotide binding pockets of the PPRC1-CBC complex are highly selective for TCT promoter-derived mRNAs (**Fig. 4c and Fig. S6i**). At +1, base-specific contacts from the conserved R1600 and the backbone of R1605 and S1606 permit cytosine alone (**Fig. 4b and Fig. S6i**). The +2 nucleotide is bound in this composite interface without base-specific contacts, whereas at +3 and +4, hydrogen bonds between the base carbonyl oxygens and the side chain of C1595 (+3U) and the backbone amide of G1598 (+4U) favour uracil over cytosine (**Fig. 4c, Fig. S6i**). Together with Y1607 blocking the +1 purine binding site, these contacts account for the sequence motif derived *de novo* at the TSSs of PPRC1 target genes (**Fig. 2j**), which reproduces the established TCT motif^3^.

PPRC1 therefore recognizes target mRNAs in a sequence-specific manner requiring a cytosine at +1 and at least three downstream pyrimidines, conferring sequence specificity on the otherwise universal cap-binding CBC. To our knowledge, this is the first regulatory mechanism shown to depend on the identity of the +1 nucleotide.

To test the structural model, we expressed Dox-inducible PPRC1 rescue constructs in the PPRC1-mAID mESC lines and measured viability after five days of endogenous PPRC1 depletion (**Fig. 4d**). While wild type PPRC1 fully rescued cell lethality caused by the depletion (**Fig. 2a**), deleting the C-terminus, or mutating residues at the RNA interface (F1526R, Y1556E/T1565E, R1599E/R1600E), the NCBP2 interface (Y1607A, F1602E, D1609R/D1611R) or the NCBP1 interface (F1631R/L1635R) each failed to rescue (**Fig. 4d**). All constructs were expressed at comparable levels on induction, as measured by the N-terminal eGFP fusion they carry (**Fig. S7a**), so loss of rescue does not reflect loss of expression. All three interfaces are therefore required for PPRC1 to support viability.

Because the structure predicts that a purine at +1 is sterically excluded, we tested whether this single nucleotide determines PPRC1 dependence. We built eGFP reporters driven by TCT promoters from Rplp1 and Rps20, together with point mutants changing only the +1 nucleotide from C to A (**Fig. 4e**). 5’ RACE confirmed that each reporter initiated transcription predominantly from the expected +1 nucleotide (**Fig. S7b**). Both wild type promoters drove robust eGFP expression, which was significantly reduced by the +1 C-to-A substitution (**Fig. 4f**). If the reduced expression from the +1A mutants reflects a failure to engage PPRC1, then depleting PPRC1 should affect the +1C reporters but not the mutants. Indeed, depletion of PPRC1 significantly reduced eGFP expression from the +1C reporters while leaving the +1A reporters largely unaffected (**Fig. 4g and Fig. S7c**). The same held at the level of promoter class: PPRC1 depletion reduced expression from the TCT promoters Rplp1 and Rps20 but not from the non-TCT promoters Ranbp3 and Ptma (**Fig. S7d, e**).

Together, these findings show the CBC- and RNA-binding interfaces are each required for PPRC1 function, and that a cytosine at +1 determines whether a promoter depends on PPRC1. Overall, the data support a model in which PPRC1 acts at TCT promoters by simultaneously engaging the CBC and the first nucleotides of the nascent transcript, coupling cap binding and sequence recognition.

### PPRC1 activates transcription by independent recruitment of HCFC1 and ATAC

Having established how PPRC1 is recruited to TCT promoters, we asked how it activates transcription. To this end, we used activator-bypass force-recruitment assays, in which TetR-mediated tethering places a candidate at an eGFP reporter bearing a minimal TCT promoter, engineered to be inactive but activatable, independently of its normal recruitment route (**Fig. 5a and Fig. S8a**)^26^. Tethered, full-length PPRC1 activated eGFP from minimal Rpl5 and Rps24 TCT reporters (**Fig. 5a**), allowing us to dissect its transcription-activating domains. Guided by sequence conservation and prior work^19,20^, we found that deleting the activation domain (ΔAD) or the HCFC1-binding motif (ΔHBM) reduced expression substantially, and the double deletion was lower still (**Fig. 5a**). Both regions therefore contribute to activation.

**Fig. 5:**
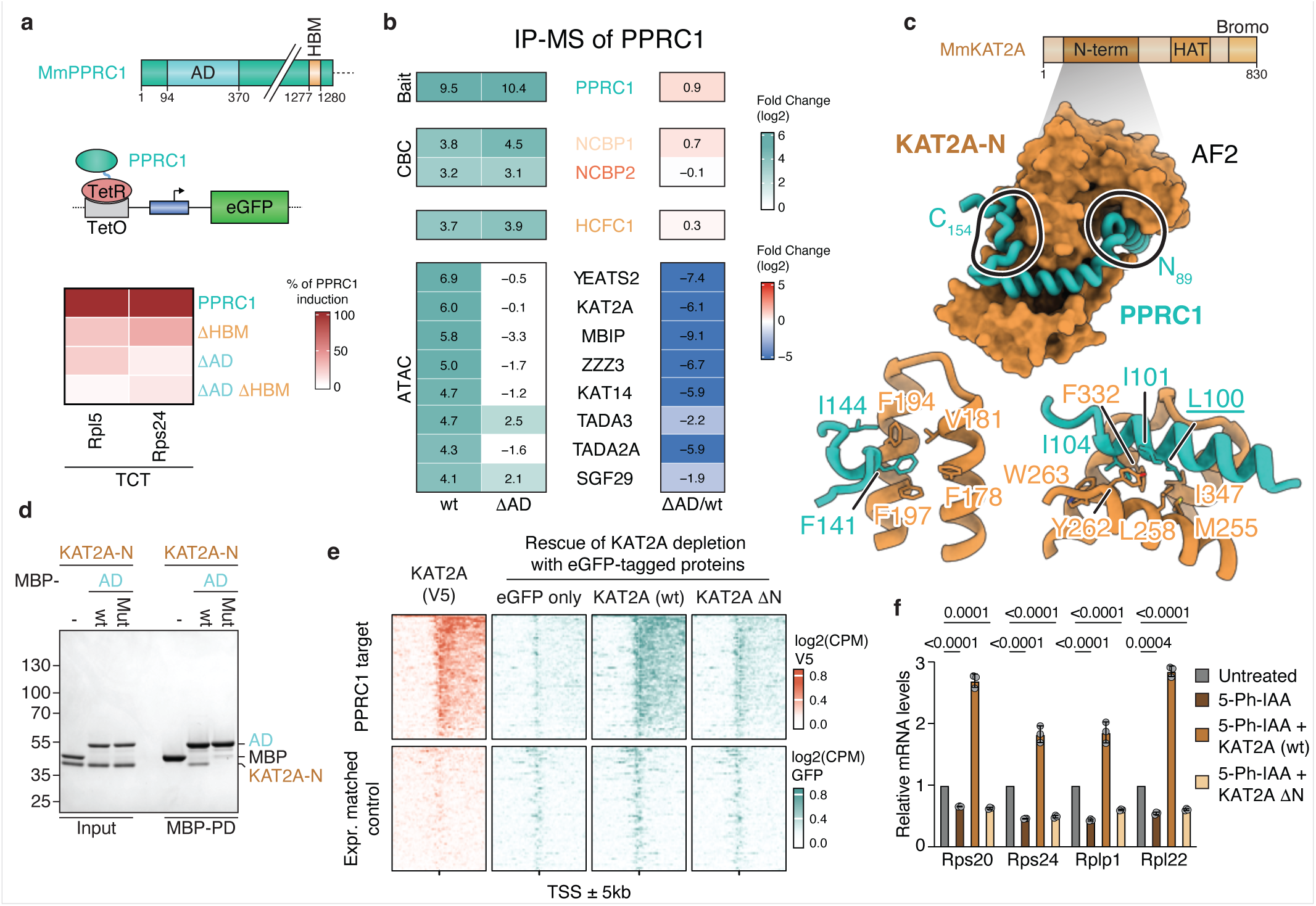
Distinct PPRC1 regions recruit HCFC1 and ATAC to activate RPGs. **(a)** Top: Domain organization of PPRC1 N-terminus: AD, activation domain; HBM, HCFC1-binding motif. Middle: Schematic of force-recruitment assay, in which TetR-fused PPRC1 constructs are tethered to TetO sites upstream of an eGFP reporter driven by minimal TCT promoters. Bottom: Heatmap showing eGFP induction in Rpl5 and Rps24 TCT reporter lines stably expressing the indicated TetR-PPRC1 constructs, measured relative to TetR-DsRed (0%) and normalized to full-length PPRC1 (100%). **(b)** Heatmap showing enrichment of selected factors after IP-MS of tagged PPRC1 or PPRC1 ΔAD. Left: enrichment of selected factors over a control. Right: enrichment of ΔAD relative to wild type. Data are from three biological replicates. **(c)** Top: Domain organization of KAT2A: HAT, histone acetyltransferase. AF2 model of the PPRC1-AD (green) with the N-terminal domain of KAT2A (orange). Bottom: Close-up views of the interaction interfaces between the PPRC1-AD and KAT2A. Side chains of key interface residues are shown as sticks. **(d)** In vitro pull-down assays testing the interaction between wild type (wt) or mutant (L100R, F141R) PPRC1-AD and KAT2A-N. Results are shown by Coomassie-stained SDS-PAGE. **(e)** CUT&RUN heatmaps of endogenously V5-tagged KAT2A (orange) and eGFP-tagged rescue constructs (green) in KAT2A-mAID cells, at PPRC1 target genes and expression-matched control promoters, centred on the TSS over a ±5 kb window. Rescue constructs were induced with Dox for 24 h and endogenous KAT2A was depleted with 5-Ph-IAA for 3 h. Data are from two biological replicates. **(f)** RT-qPCR of the indicated RPGs after KAT2A depletion, with or without rescue by eGFP-tagged KAT2A (wt) or KAT2A ΔN. Values are normalized to ActB and to untreated cells. Expression of the rescue constructs is shown in Fig. S8j. Data are from three biological replicates.

AlphaFold2 predicted that the PPRC1 HBM is bound to the Kelch domain of the transcriptional coactivator HCFC1 (**Fig. S8b, c**), which regulates CGI-type promoters by directly recruiting TFIID^27^. Consistent with this interaction and a functional role, rapid depletion of HCFC1 reduced the expression of PPRC1-dependent genes (**Fig. S8d**)^27^.

To identify the factors the AD recruits, we performed comparative quantitative IP-MS of wild type PPRC1 and PPRC1 ΔAD (**Fig. 5b, Fig. S8e and Table S3**). Both baits recovered the CBC subunits NCBP1 and NCBP2 and HCFC1 at comparable levels, consistent with these interactions being mediated outside the AD. In contrast, all eight subunits of the ATAC coactivator complex recovered with wild type PPRC1 were strongly depleted in the ΔAD IP (**Fig. 5b and S8f**)^28^, identifying ATAC as an AD-dependent interaction. Although previous studies have linked ATAC to RPG regulation^29–32^, its recruitment mechanism had remained unclear. These data suggest that PPRC1 recruits ATAC to regulate RPG expression.

AlphaFold2 predicted a direct interaction between the PPRC1 AD and the N-terminal domain of the ATAC acetyltransferase subunit KAT2A, through two distinct contact sites (**Fig. 5c and Fig. S8g**). Moreover, recombinant KAT2A-N bound the PPRC1 AD *in vitro*, and single substitutions in PPRC1 (L100R, F141R) at each predicted KAT2A interface abolished binding (**Fig. 5d**).

To test whether this interface directs KAT2A to PPRC1 target genes, we generated an mESC line carrying a V5-mAID-tagged KAT2A and mapped occupancy by CUT&RUN. Endogenous KAT2A localized to PPRC1 target genes but was absent from expression-matched control genes (**Fig. 5e and Fig. S8h, i**). We then depleted endogenous KAT2A and ectopically expressed either full-length KAT2A or a mutant lacking the PPRC1-binding N-terminal domain (ΔN; residues 442-830). Full-length KAT2A restored occupancy at PPRC1 targets, whereas ΔN did not, despite comparable expression (**Fig. 5e and Fig. S8j**). To ask whether this recruitment is required for RPG expression, we performed RT-qPCR and the depletion-rescue experiment in cells additionally lacking the redundant paralog KAT2B (**Fig. S8k and Table S3**). KAT2A depletion reduced mRNA levels of Rps20, Rps24, Rplp1 and Rpl22, and these were rescued by ectopic expression of full-length but not ΔN KAT2A (**Fig. 5f**). Together, these data suggest that PPRC1 recruits the ATAC complex via KAT2A to activate RPG expression.

Overall, our data suggest that PPRC1 co-transcriptionally recognizes the nascent mRNAs generated at TCT promoters and recruits the transcriptional coactivators HCFC1 and ATAC. This architecture predicts a positive feedback loop: once a TCT promoter is transcribed, PPRC1 binding reinforces promoter activity when transcription initiates from a +1C but not from the canonical +1A.

### Transcript-encoded positive feedback at TCT promoters

The data above place PPRC1 on the nascent transcript, downstream of initiation, yet its depletion reduces transcription from TCT promoters. This raises the possibility that PPRC1 acts back on the promoter from which the transcript originated, such that the identity of the +1C nucleotide boosts the activity of its own gene.

To test this model, we generated eGFP reporters using minimal promoters in which the upstream regions of the Rplp1 and Rps20 promoters were scrambled while the core promoter, including the +1 nucleotide, was left intact (**Fig. 6a**). The scrambled promoters were inactive on their own (**Fig. S9a**), allowing us to supply activation artificially. Specifically, we placed a TetO array^33^ upstream to recruit TetR fused to an FKBP12^F36V^ degron^34^ carrying the PPRC1 activation domain. The tethered activator yielded comparable induction of reporters carrying either the wild type +1C or a single substitution to +1A, the purine that the structure predicts the +1 pocket cannot accommodate (**Fig. S9b**). 5’ RACE confirmed that both initiated at the intended +1 nucleotide (**Fig. S9c**), monitoring reporter mRNA levels following global transcription inhibition with triptolide showed that the +1C and +1A transcripts have similar stabilities (**Fig. S9d**), and treatment with dTAG-V1 and/or Dox abolished reporter activity long term (24 hours; **Fig. S9e, f**), together validating the experimental setup.

**Fig. 6:**
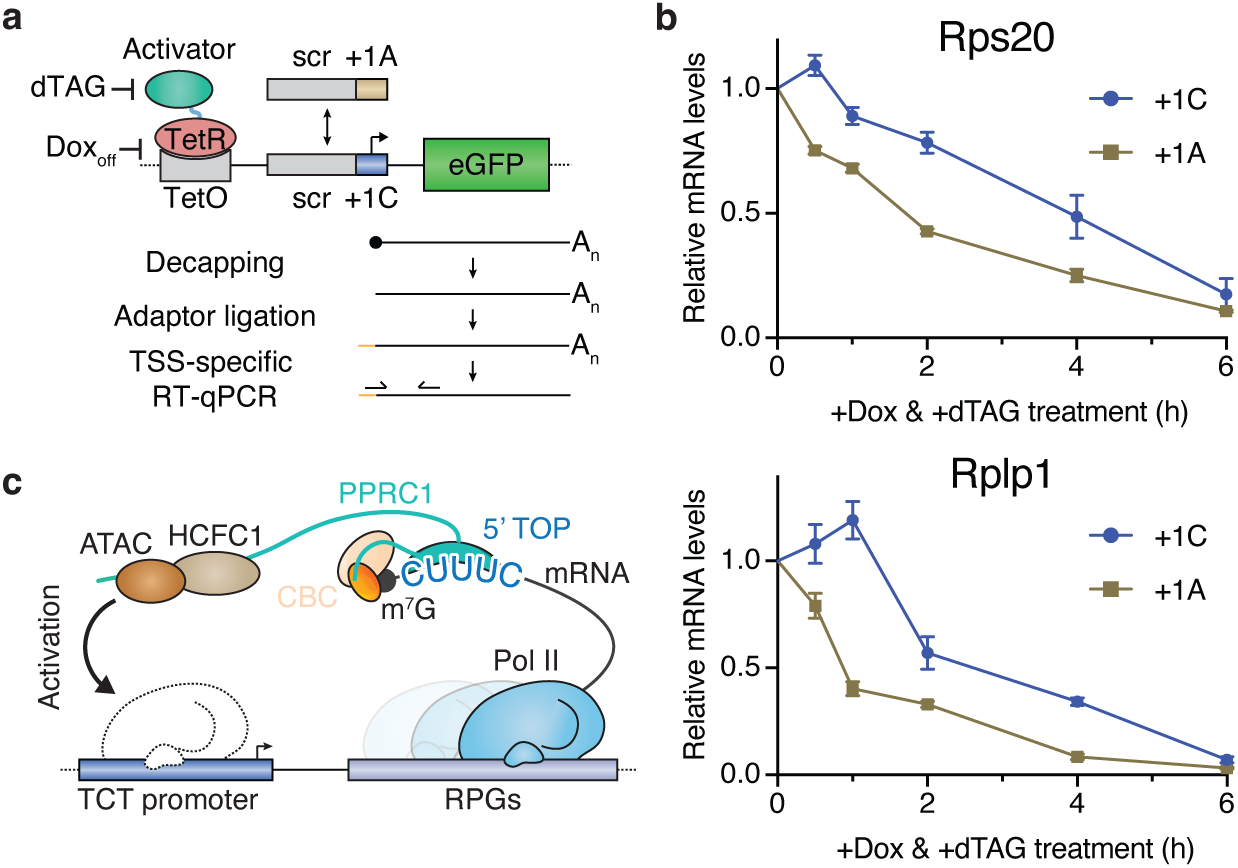
PPRC1 boosts transcription of TCT-derived +1C transcripts. **(a)** Schematic of the positive feedback reporter assay. The upstream region of TCT promoters were scrambled (scr) while the core promoter and +1 nucleotide (+1C or +1A) were left intact, rendering the promoter inactive; activation was supplied by a TetR-FKBP12^F36V^-PPRC1-AD fusion bound to upstream TetO sites, and removed by dTAG-V1 (degrading the activator) and Dox (releasing TetR from DNA). Below: workflow for TSS-specific quantification: decapping, ligation of a 5’ adapter, reverse transcription, and qPCR across the adapter-transcript junction. **(b)** Time-course of TSS-specific reporter transcript levels after activator removal by Dox and dTAG-V1 treatment, for Rps20 (top) and Rplp1 (bottom) reporters carrying +1C or +1A. Values are normalized to ActB and to the 0 h time point. **(c)** Model of PPRC1 action at TCT promoters of RPGs: The PPRC1 C-terminus engages the CBC and the first nucleotides of nascent TCT-derived mRNAs (5’ TOP motif), and the PPRC1 N-terminus recruits HCFC1 and the KAT2A-containing ATAC complex to the TCT promoter. This positive feedback loop boosts transcription of TCT-promoter-driven RPGs.

This setup separates the initiating signal from the transcript it produces. Because activation is supplied by the tethered activator rather than by the native upstream sequence and because the two versions differ only in the identity of the +1 nucleotide (+1C versus +1A) that produce mRNAs with similar stabilities, any difference between +1C and +1A after the activator is removed must arise downstream of initiation.

Using this setup, we rapidly removed the activator and tracked TSS-specific transcript levels over six hours by decapping, adapter ligation, and TSS-specific RT-qPCR (**Fig. 6a**). Transcripts from the +1C reporters persisted substantially longer than those from the +1A mutants. For both Rplp1 and Rps20, +1A levels fell within the first hour and were largely gone by 4 hours, whereas +1C levels were maintained for 2-4 hours before declining (**Fig. 6b**). These data are consistent with the cytosine at +1 boosting expression potentially leading to sustained transcription after the initiating activator is withdrawn, with the transcript feeding back on the promoter that produced it.

These results support a model in which PPRC1 loads onto nascent TCT-derived mRNA by simultaneously engaging the CBC and the first nucleotides of the transcript, then recruits HCFC1 and KAT2A to the promoter, reinforcing transcription of its own gene (**Fig. 6c**). The +1 nucleotide thus acts as a signal to boost transcription by positive feedback, and in our setup this effect is sufficiently strong to even sustain transcription in the absence of activators.

## Discussion

Core promoter elements are generally read at the DNA level. For example, TBP binds the TATA-box and TFIID the initiator DNA sequence. Here we find that the defining feature of the TCT motif is read differently. PPRC1, together with the CBC, engages the +1 cytosine and downstream pyrimidines in the nascent mRNA. TCT promoter identity is therefore recognized at the level of nascent RNA, i.e. via the promoter’s own product.

Transcription begins within the TCT motif, so the sequence that marks the promoter also makes up the first few nucleotides of the mRNA. Our cryo-EM structure shows how this feature is exploited: PPRC1 docks on the CBC and, together with NCBP2, forms a composite pocket that accommodates only a cytosine at +1 while Y1607 of PPRC1 fills the adjacent purine-binding site on NCBP2. The result is a sequence-specific reader, built by bringing PPRC1 to the universal mRNA 5’ cap reader, the CBC, which converts this complex to a promoter class specific machinery.

Intriguingly, the same terminal pyrimidine tract is used for two levels of regulation. In the cytoplasm, LARP1 binds 5’ TOP mRNAs to couple their translation to mTORC1 signalling^35–37^. In the nucleus, PPRC1 and the CBC read the same nucleotides to reinforce transcription of these mRNAs. A single element thus coordinates both mRNA production and translation through unrelated mechanisms that converge on the same cap-proximal sequence.

Why transcription initiates at a cytosine, rather than at the purine found at most Pol II promoters, is a separate question. Our reporters show that mutating the +1 position from C to A abolishes PPRC1 dependence without moving the start site, so whatever positions the start site appears to operate independently of the transcribed nucleotide. Our results indicate that +1 cytosine recruits PPRC1 and renders these promoters PPRC1-dependent. What enables efficient initiation from a pyrimidine remains unresolved. Candidates might include TBP bound to TATA-boxes found in many RPG promoters, which are generally known to function in TSS selection^38^, and potentially also TBP’s paralog TRF2, which can substitute for TBP at TCT promoters in flies^7^, as well as the intrinsic properties of the transcription initiation complex.

PPRC1 has previously been studied as a coactivator of NRF-1-dependent transcription and a regulator of mitochondrial biogenesis^19,20^. Here, we find that its acute depletion reduces nascent transcription almost exclusively at RPGs, with no comparable effect on the respiratory program, results that presumably reflect different timescales.

Finding PPRC1 required a screen that could act and report within hours, and the approach generalises beyond this question. Earlier work relied on knockdown or overexpression over days^20,39^, conditions under which direct effects would be difficult to separate from secondary consequences of impaired ribosome production. Combining haploid genetics, intein-based selection, auxin-inducible protein degradation and rapid functional readouts enables such screens. Through this approach, we tagged over 75% of expressed protein-coding genes in a single pooled experiment without leaving a selection marker on the tagged protein. Pairing this with a reporter that measures production rather than decay enables the rapid scoring of transcriptional defects before the consequences of losing essential proteins manifest. Substituting other readouts would extend the strategy beyond gene expression and complement similar approaches^40,41^.

Finally, the recognition of nascent mRNA links a gene’s transcriptional output directly to its continued activation, establishing a self-reinforcing transcriptional mechanism. TCT promoter identity determines where this reinforcement can occur, and nascent RNA restricts it to promoters that are already transcribing. As ribosome production lies at the heart of growth control, such dually controlled reinforcement may allow cells to amplify ribosome production when growth is favoured while retaining the flexibility to shut it down. It seems clear that the novel mechanism described here that controls ribosome production and cell growth is likely involved in cancer, and indeed, the accompanying preprint by Sur et al. (bioRxiv 2026) demonstrates that MYC directly regulates PPRC1 to control cell growth, with cancer-protective effects when this connection is disrupted.

## Supplementary data Figure legends

**Supplementary data Fig. 1:**
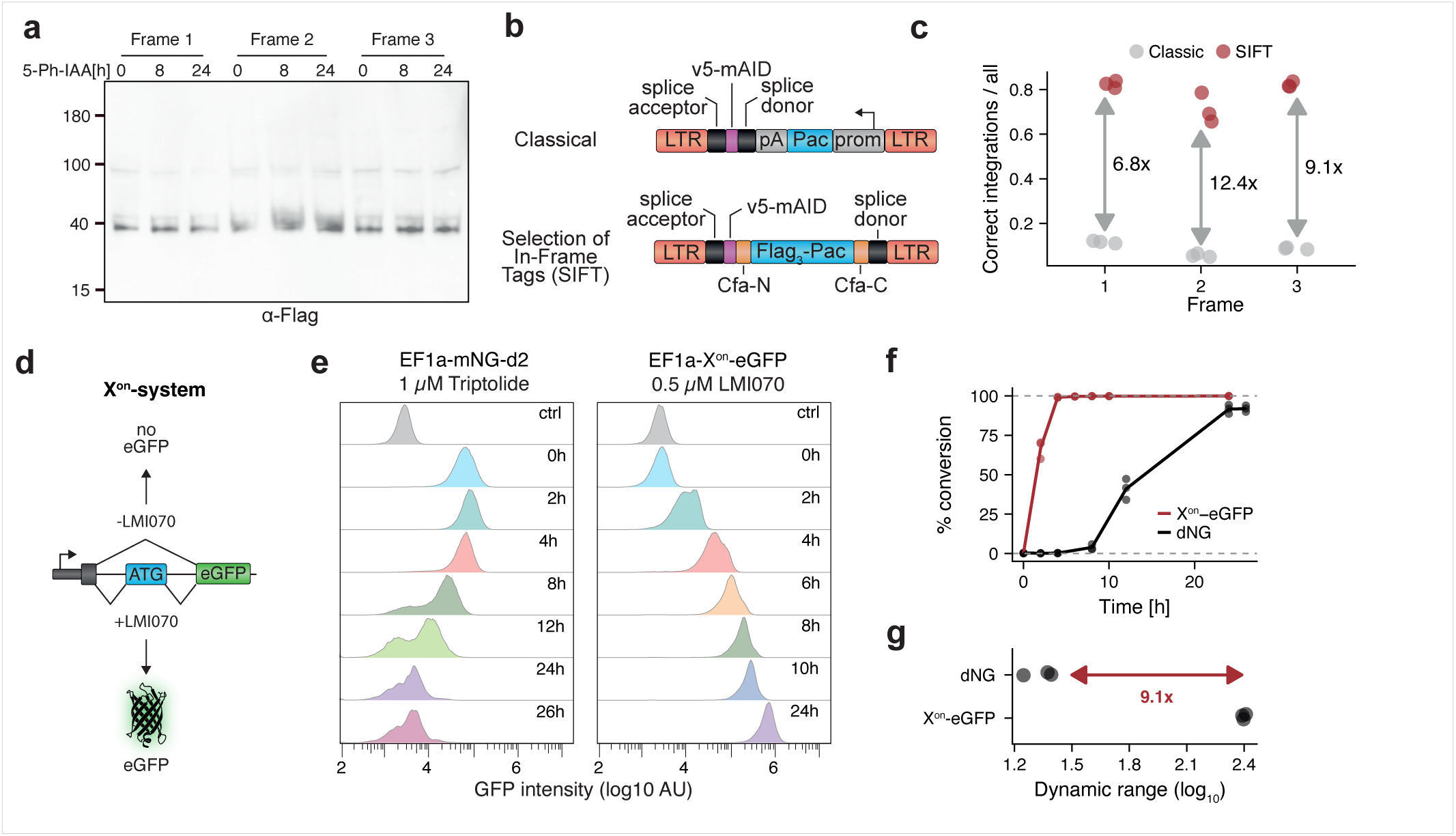
Efficacy of high-throughput protein tagging via synthetic exon and X^on^-based fluorescent reporters. **(a)** Western blot against FLAG from cell lysates with stably integrated SIFT lentiviruses before (0 h) and after (8 and 24 h) 5-Ph-IAA treatment. Cells were transduced with reading-frame-specific lentiviruses separately. Related to Fig. 1c. **(b)** Scheme comparing classical and SIFT gene trap vectors. PAC, puromycin N-acetyl transferase; pA, polyadenylation site; prom, promoter; LTR, long terminal repeat. **(c)** Fraction of in-frame integrations observed after puromycin selection of mESCs transduced with SIFT reading-frame-specific gene trap vectors (red). Observed frequencies of antisense integrations for each frame in the samples selected using “classical” selection are shown as a reference (grey). N = 3 technical replicates. **(d)** Schematic of the X^on^ system. In the absence of LMI070, the exon carrying an ATG start codon is skipped, and no eGFP is produced. Adding LMI070 allows splicing of the start codon-containing exon, and eGFP is produced. **(e)** Representative density plots showing changes in GFP signal in clonal mESC lines with X^on^-eGFP or mNeonGreen-mODC2 (dNG) reporters after LMI070 or triptolide treatment measured by flow cytometry. **(f, g)** Quantification of 3 biological replicates from (e). **(f)** Fraction of cells switching from GFP+ to GFP- (dNG) or GFP- to GFP+ (X^on^-eGFP). **(g)** Dynamic range of X^on^-eGFP and dNG reporter cell lines.

**Supplementary data Fig. 2:**
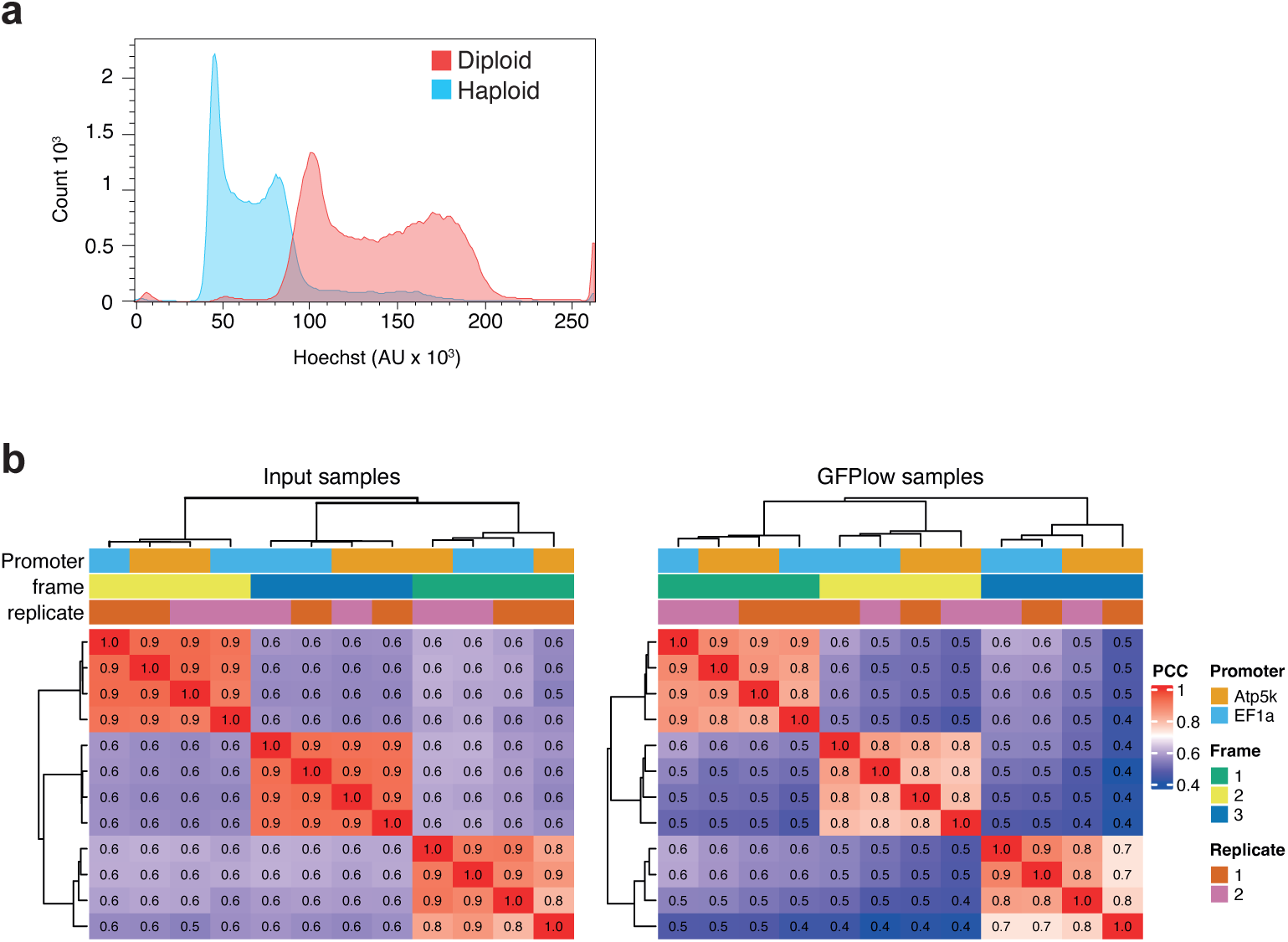
Quality control for high-throughput degron-based screens. **(a)** Representative analysis of genome content of haploid mESCs used for the degron screens. Haploid mESCs and control diploid mESCs were stained with Hoechst 33342 and analysed by flow cytometry. **(b)** Heatmap showing Pearson cross correlation (PCC) for Input and GFPlow samples. Promoter, frame and replicate of each sample are colour coded.

**Supplementary data Fig. 3:**
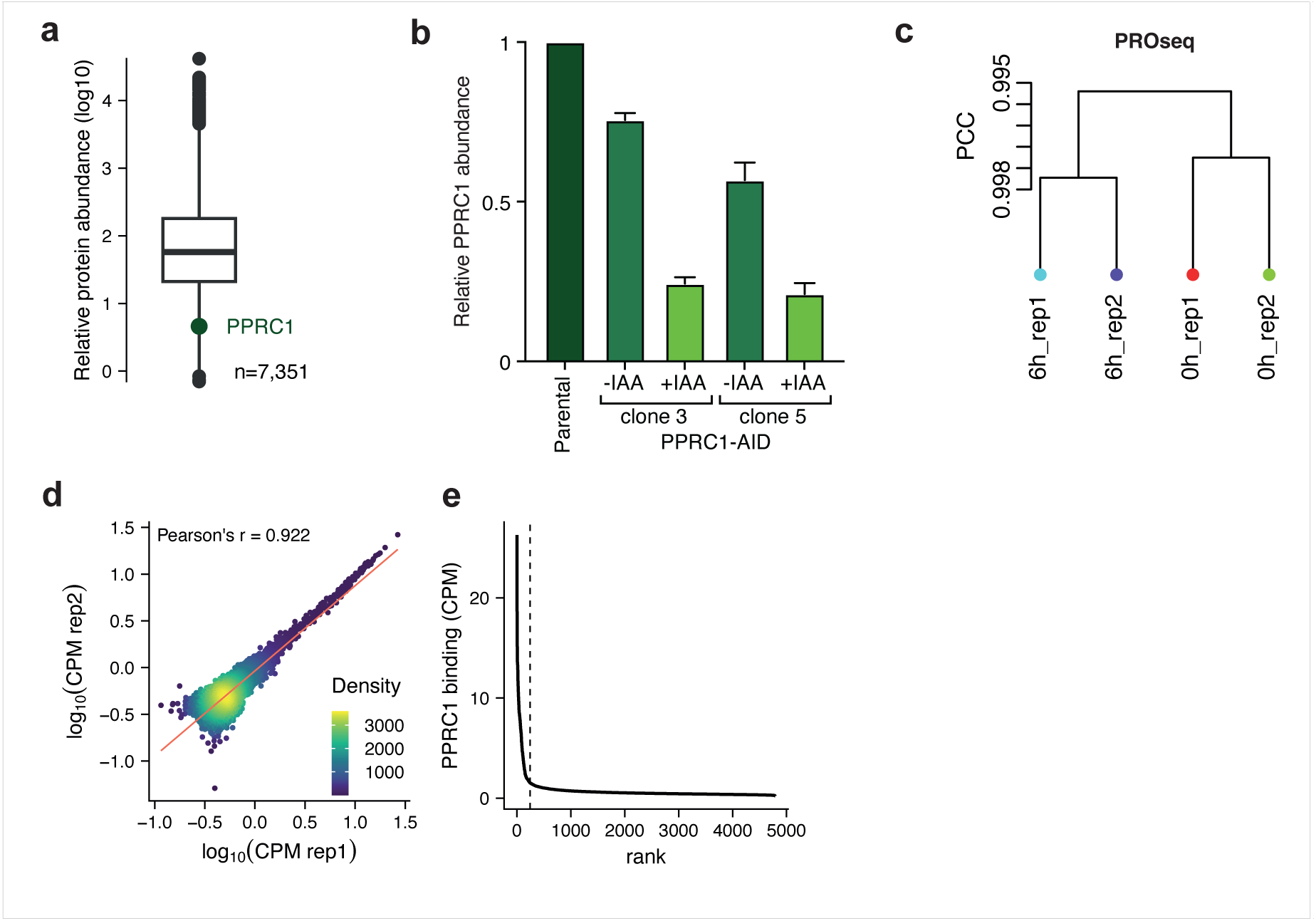
PPRC1 mAID cell line validation, PPRC1 PRO-seq and ChIP-seq experiments. **(a)** Relative protein abundance of PPRC1 in mESCs measured by targeted MS using scheduled Parallel Reaction Monitoring (sPRM). Box plots indicate the median (central line), 25^th^-75^th^ percentiles (box), and 1.5x interquartile range (whiskers). Data are from three biological replicates. **(b)** Relative abundance of PPRC1 in 2 independent clones in conditions where PPRC1 is present (-IAA, dark green) and where PPRC1 is depleted for 3h (+IAA, light green) normalized to parental cells. Data are from three biological replicates. **(c)** Dendrogram showing Pearson Cross Correlation (PCC) across PRO-seq samples. **(d)** Scatter plot of PPRC1 ChIP-seq signal for two replicates across the union of all called PPRC1 peaks. Linear fit and Pearson’s r value are shown. CPM, counts per million. **(e)** Ranked PPRC1 ChIP-seq signal over PPRC1 peaks. Empirically determined cutoff for high-confidence PPRC1 peaks is shown as a dashed line.

**Supplementary data Fig. 4:**
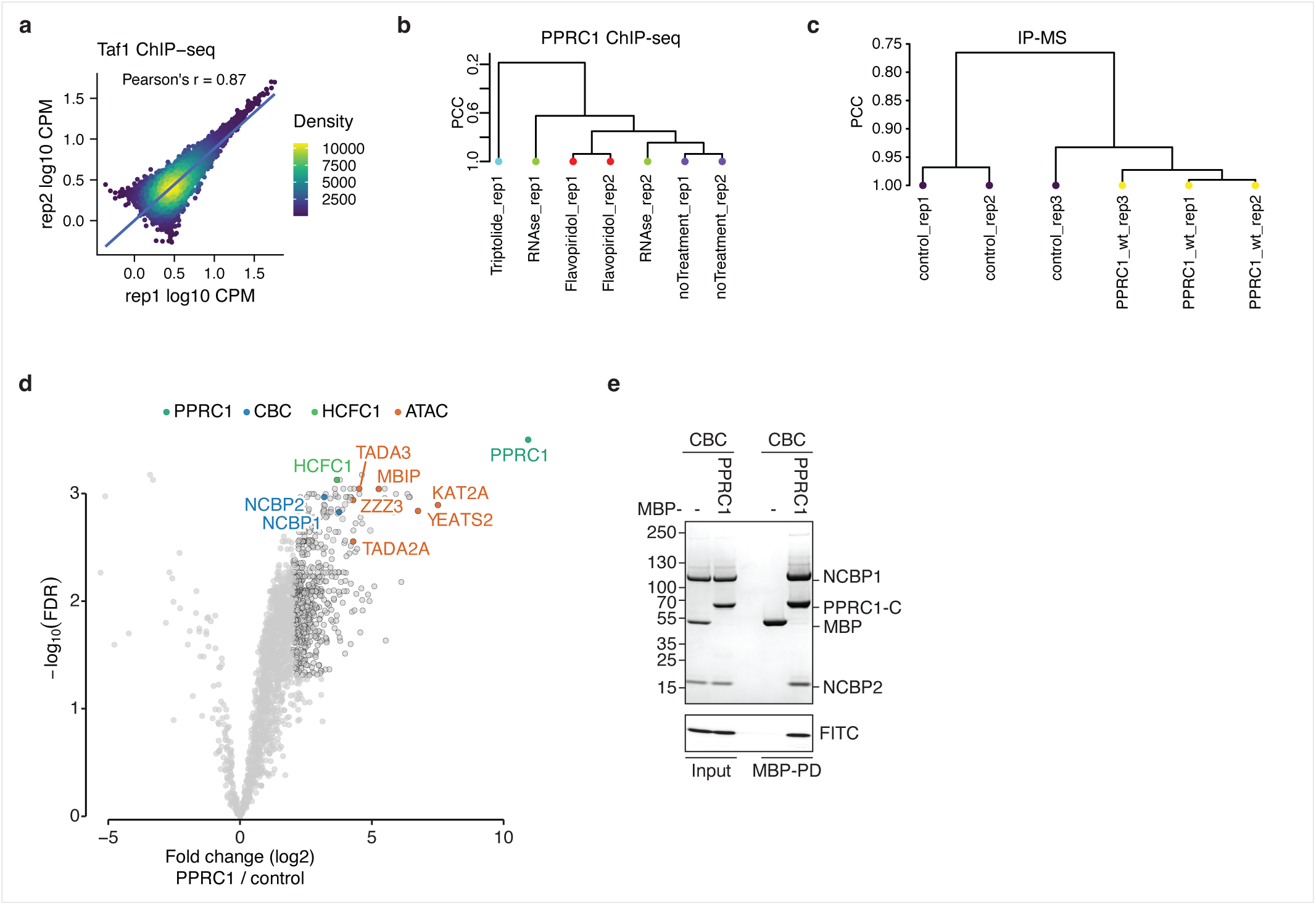
ChIP-seq and IP-MS validation. **(a)** Scatter plot of TAF1 ChIP-seq signal for two replicates across the union of TAF1 peaks. Linear fit and Pearson’s r value are shown. CPM, counts per million. **(b)** Dendrogram of PCC comparing PPRC1 ChIP-seq signal across samples over PPRC1 peaks. **(c)** Dendrogram of PCC comparing protein abundance from IP-MS experiments for control and PPRC1 baits. **(d)** Volcano plot of proteins identified by PPRC1 IP-MS versus an IP-MS control. Significantly enriched proteins (log2FC > 2, FDR < 0.05) are coloured. PPRC1, CBC, HCFC1 and ATAC complex components are highlighted and labelled. Data are from three biological replicates. **(e)** *In vitro* pulldown assay probing the PPRC1-CBC and PPRC1-RNA interaction. MBP served as a negative control. SDS-PAGE analysis (Coomassie stain; top) of a representative pull-down is shown. FITC-labelled RNA is detected by in-gel fluorescence (bottom).

**Supplementary data Fig. 5:**
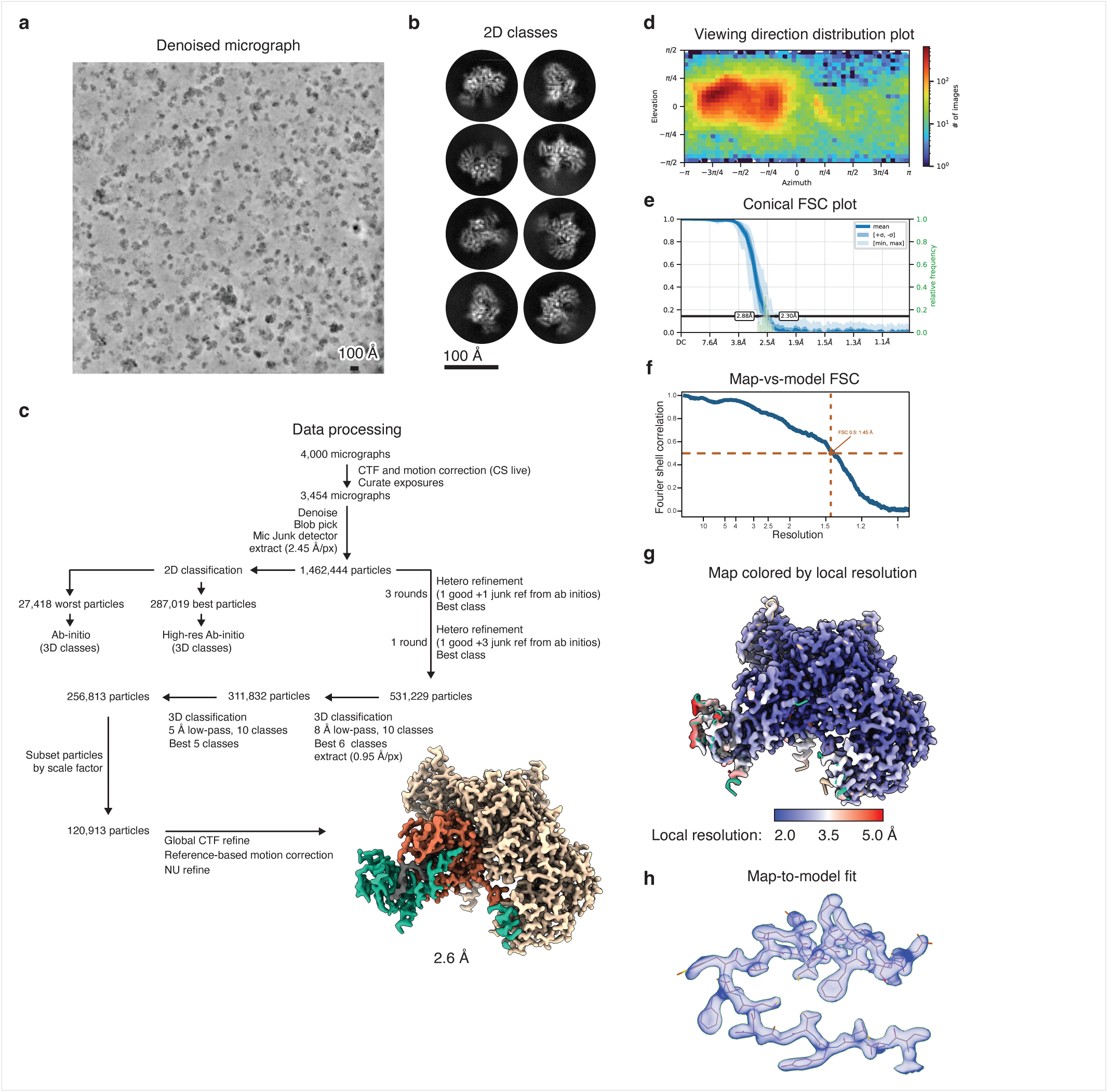
Cryo-EM structure. (a) Example denoised micrograph. **(b)** Representative 2D classes. **(c)** Particle classification of cryo-EM data. Please refer to methods for more details. **(d)** Particle viewing direction distribution plot. **(e)** Conical (directional) FSC plot calculated at a half angle of 20°. The indicated values of 2.88 Å and 2.3 Å correspond to the spread of resolution estimates over direction to assess isotropy. **(f)** Map-vs-model FSC curve, calculated with the LocScale sharpened map. **(g)** Map coloured by local resolution. **(h)** Example map-to-model fit.

**Supplementary data Fig. 6:**
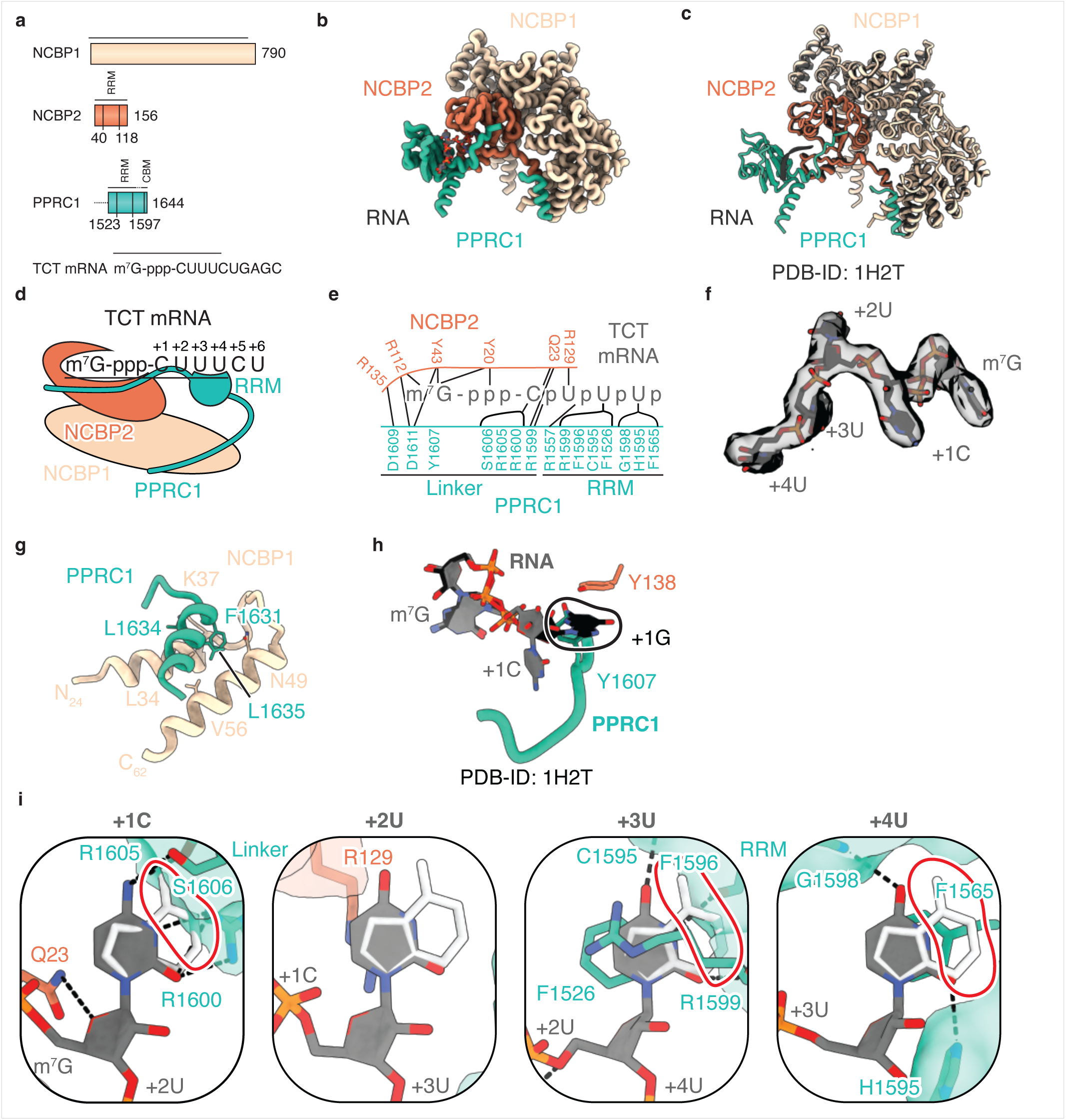
PPRC1-CBC-TCT mRNA structure. **(a)** The domain organization of PPRC1 C-terminus, NCBP1 and 2 as well as the sequence of the TCT mRNA. RRM, RNA recognition motif; CBM, cap binding complex binding motif. Regions included in the atomic model are indicated with a black line. **(b)** Cartoon representation of the PPRC1-CBC-TCT mRNA model. Colouring as in Fig. 4a. **(c)** Superposition of CBC (PDB-ID: 1H2T)^25^ with the PPRC1-CBC-TCT mRNA complex. CBC is shown in grey and PPRC1-CBC-TCT mRNA is coloured as in (b). **(d)** Simplified cartoon schematic of the domain arrangement of the PPRC1-CBC-TCT mRNA complex. **(e)** Detailed interaction of NCBP2 and PPRC1 residues with the TCT mRNA. Lines indicate direct interactions between the connected residues. **(f)** TCT-derived mRNA is shown as sticks as well as the cryo-EM density. **(g)** Details of PPRC1’s CBM interface with NCBP1. Regions that are not involved in binding are omitted for clarity. Side chains of key interface residues are shown as sticks. Colours are as defined in (b). **(h)** Details of the +1 nucleotide binding sites in the CBC (PDB-ID: 1H2T)^25^ superposed on the PPRC1-CBC-TCT mRNA complex. +1G is coloured in black and the +1C is coloured in grey. The linker region of PPRC1 (Y1607) blocks the +1 purine binding site in the PPRC1-CBC-TCT mRNA complex. **(i)** Details of PPRC1-RNA nucleotide binding pockets. Side chains of key interface residues are shown as sticks. For each position a purine was modelled and resulting steric clashes with PPRC1 are highlighted by red circles.

**Supplementary data Fig. 7:**
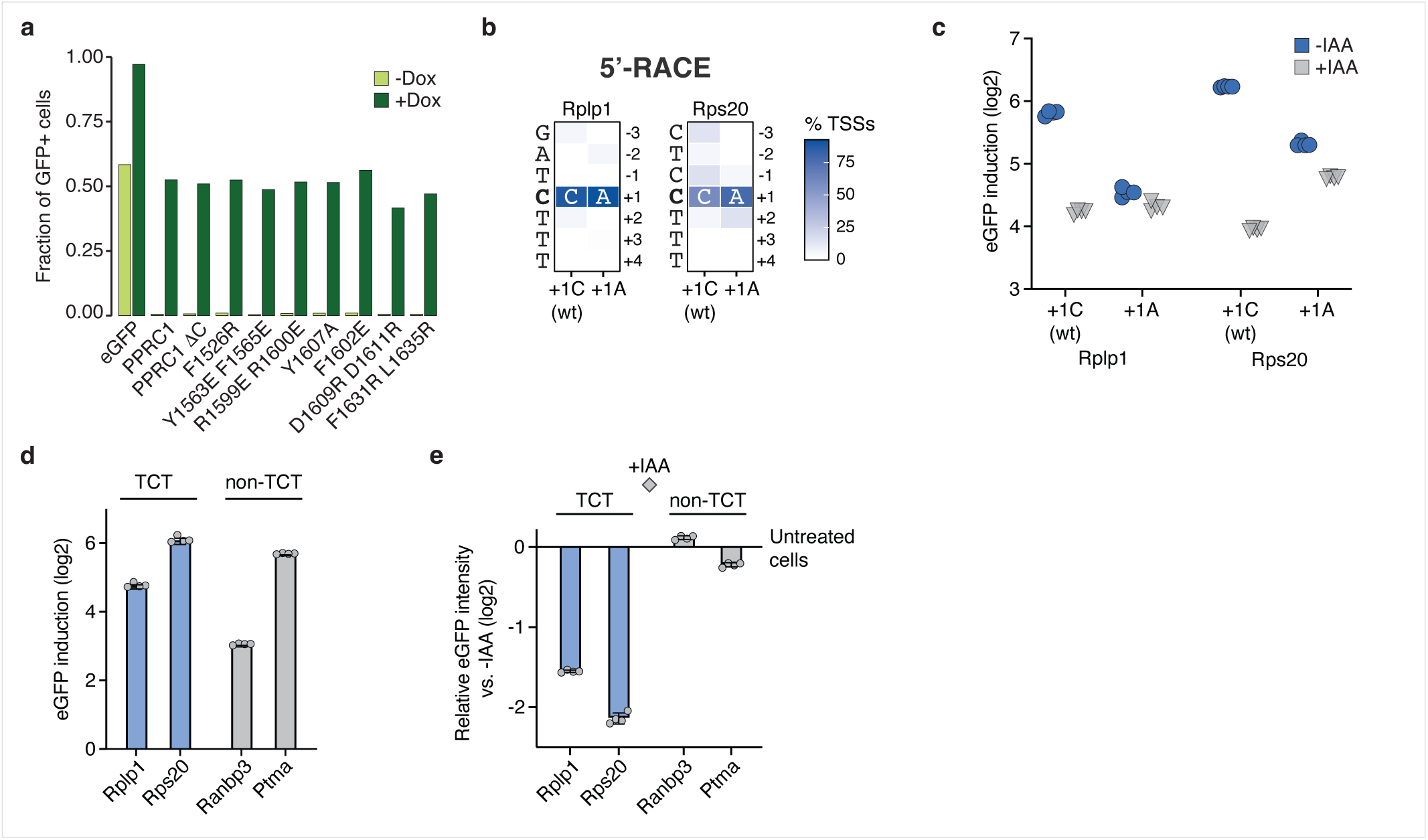
PPRC1-CBC-TCT mRNA structure validation. **(a)** Bar plot showing the fraction of GFP-positive cells expressing the rescue constructs before (-Dox) and after induction (+Dox). **(b)** 5’ RACE of indicated reporter constructs validates correct TSS choice of reporter promoter constructs. **(c)** Log2-fold change of eGFP expression levels of indicated +1 nucleotide promoter reporter constructs compared to control cells in the presence (-IAA) or absence (+IAA) of PPRC1. Data are from four biological replicates. **(d)** Log2-fold induction of eGFP expression levels from indicated promoter reporter constructs compared to control cells. Promoter class is indicated as TCT or non-TCT. Data are from four biological replicates. **(e)** Relative log2-fold change of eGFP induction of reporter constructs from (d) after rapid IAA-dependent depletion of PPRC1 compared to untreated cells (-IAA). Data are from three biological replicates.

**Supplementary data Fig. 8:**
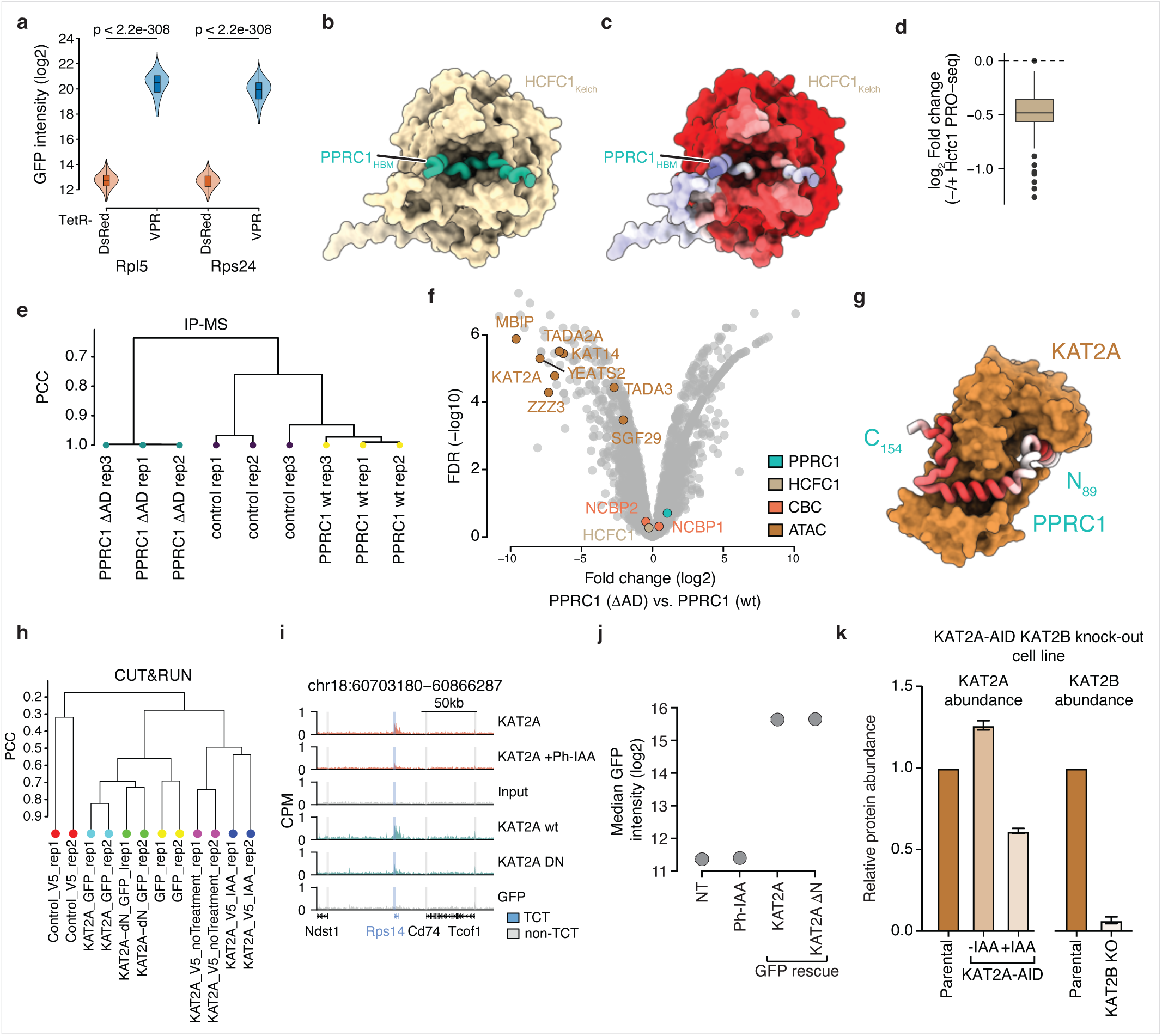
PPRC1 drives TCT promoter containing genes. **(a)** eGFP intensity in reporter cell lines with minimal promoters used for force-recruitment assays, stably expressing TetR-DsRed (control) or TetR-VPR, measured by flow cytometry. Statistical significance was assessed using a one-sided Wilcoxon test. **(b, c)** AlphaFold2 model of the PPRC1 HBM (residues 1272-1285) in complex with HCFC1 Kelch domain (residues 1-361). PPRC1 is coloured in green and HCFC1 is coloured in light yellow (b). Proteins are coloured by pLDDT (predicted local distance difference test; c). **(d)** Boxplot **of** log2-fold change of PPRC1 target genes in PRO-seq after 3 h depletion of HCFC1. Box plots indicate the median (central line), 25^th^-75^th^ percentiles (box), and 1.5x interquartile range (whiskers). **(e)** Dendrogram of PCC comparing protein abundance from IP-MS experiments for control and PPRC1 baits. **(f)** Volcano plot of proteins identified by IP-MS of PPRC1 ΔAD versus wild type PPRC1. Proteins of interest: PPRC1, HCFC1 as well as CBC and ATAC complex components are highlighted and labelled. Data are from three biological replicates. **(g)** AlphaFold2 model of the PPRC1 AD (residues 89-154) complexed with an N-terminal KAT2A domain (residues 75-378). PPRC1 AD is coloured by pLDDT. **(h)** Dendrogram of PCC comparing CUT&RUN experiments for the KAT2A depletion-rescue experiment. **(i)** Genome browser view of KAT2A depletion-rescue experiment CUT&RUN signal. TCT (blue) and non-TCT (grey) promoters are highlighted for reference. **(j)** Median GFP intensity of eGFP-tagged rescue constructs used in the RT-qPCR experiment. **(k)** Relative abundance of KAT2A and KAT2B in conditions where KAT2A is present (-5-Ph-IAA, dark orange) and where KAT2A is depleted for 3 h (+5-Ph-IAA, light orange) as well as the abundance of KAT2B in KAT2B KO cells. Levels are normalized to protein levels in parental cells. Data are from three biological replicates.

**Supplementary data Fig. 9:**
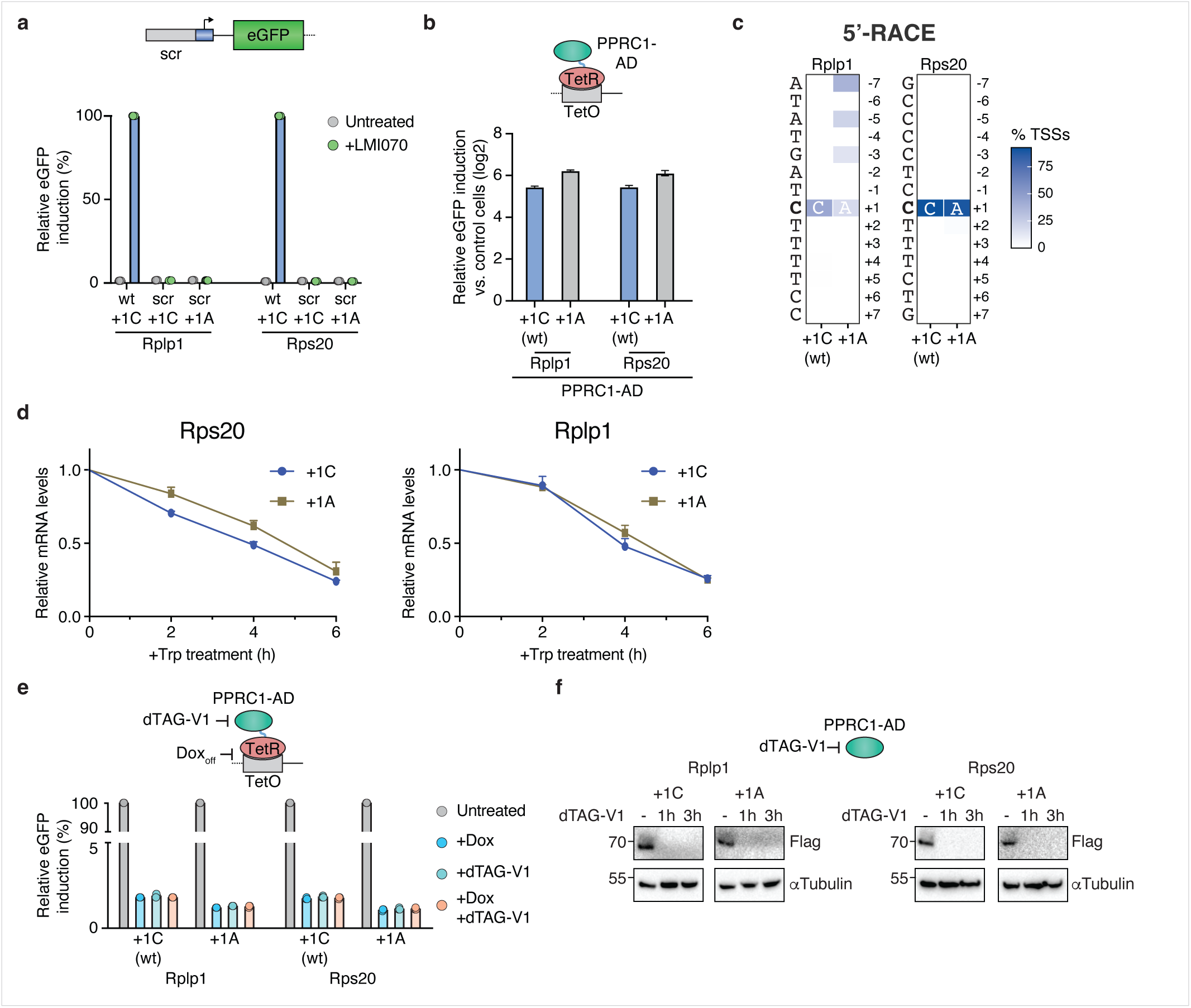
Control experiments for PPRC1-dependent boost of transcription of +1C transcripts. **(a)** eGFP induction from the upstream scrambled minimal TCT reporters in the absence or presence of LMI070, normalized to GFP levels of the induced +1C wild type reporter. Data are from four biological replicates. **(b)** eGFP induction from the same reporters (a) after force-recruitment of the TetR-PPRC1-AD activator, normalized to control cells lacking the activator. Data are from three biological replicates. **(c)** 5’ RACE of indicated reporter constructs validates correct TSS choice. **(d)** Time-course of reporter transcript levels after transcription inhibition by triptolide treatment, for Rps20 (left) and Rplp1 (right) reporters carrying +1C or +1A. Values are normalized to 7SK RNA and to the 0 h time point. **(e)** eGFP induction from the reporters after activator removal by Dox, dTAG-V1, or both treatments, GFP levels were normalized to untreated cells. Data are from three biological replicates. **(f)** Western blot of the TetR-activator in the reporter cell lines (c; anti-FLAG) for untreated cells or after 1 or 3 h of dTAG-V1 treatment. Loading control: anti-tubulin.

## Supplementary Table legends

**Supplementary Table 1: Degron-based genetic screens**

Enrichment analysis results for the degron-based screen showing odds ratios between the GFPlow and the input populations and a statistical comparison of odds ratios across the screens.

**Supplementary Table 2: PRO-seq**

DESeq2 results for the PPRC1 PRO-seq experiment, listing the base mean expression, log2-fold change, adjusted p-value, presence of a TCT motif, and promoter binding of PPRC1 for each gene.

**Supplementary Table 3: Proteomics**

Each sheet contains the results from a single MS experiment. For each protein identified, the table lists its UniProt accession, gene name, and the intensity values for each replicate under the sample and control conditions. Calculated values include the log2 fold change and the adjusted p-value.

**Supplementary Table 4: Cryo-EM data**

This file contains Cryo-EM data collection, refinement and validation statistics for the CBC-PPRC1-TCT RNA complex.

**Supplementary Table 5: Reagents and resources**

This file contains separate sheets listing the cell lines, plasmids, oligonucleotides, qPCR primers and RNAs used in this study.

## Acknowledgements

We thank our colleagues in the Stark and Plaschka groups for their support and insightful discussions. The authors acknowledge the VBCF Electron Microscopy core facility for ultrastructural analysis and imaging; the following IMP/IMBA/GMI facilities: the BioOptics Facility for flow cytometry support and the Proteomics Facility for proteomics analyses. LC-MS measurements were performed using the VBCF instrument pool. We thank Beverly L. Davidson for sharing the X^on^ plasmids; Oliver Bell and Ulrich Elling for sharing haploid mESCs. We thank Stefan L. Ameres for sharing Cas9-encoding plasmids.

K.S. is supported by an EMBO postdoctoral fellowship (352-2024) and a Postdoc. Mobility fellowship from the Swiss National Science Foundation (SNSF; P500PB_225656). M.V. was supported by the VIP^3^ postdoctoral fellowship. F.N. was supported by a Boehringer Ingelheim Fonds PhD fellowship. M.K.V. is supported by a FWF ESPRIT fellowship (ESP7844224).

Research in the laboratory of C. Plaschka is supported by Boehringer Ingelheim, the European Research Council under the European Union’s Horizon Europe research and innovation programme (ERC-2025-CoG 101231907 FATERNA), and by the Austrian Science Fund (FWF) doc.funds program DOC177-B (RNA@core: Molecular mechanisms in RNA biology).

Research in the Stark group is supported by Boehringer Ingelheim, the Austrian Research Promotion Agency (FFG, FO999902549), the FWF (10.55776/P36971, 10.55776/PAT3564423) and the Vienna Science and Technology Fund (WWTF; 10.47379/LS24012).

Basic research at the IMP is supported by Boehringer Ingelheim GmbH and the Austrian Research Promotion Agency (FFG, FO999902549). For the purpose of Open Access, the authors have applied a CC BY public copyright license to any Author Accepted Manuscript (AAM) version arising from this submission.

## Author contributions

M.V. established, conducted and analysed the degron-based genetic screens. F.N. generated and validated the PPRC1-mAID line with help from K.S.; F.N. performed PRO-seq and ChIP-seq experiments. K.S. carried out AF2/AF3 predictions, competition assays, the rescue assays, reporter assays, force-recruitment assays, *in vitro* binding assays, IP-MS as well as CUT&RUN experiments. G.W. generated and validated the mAID-KAT2A line with support from M.V. and K.S.; M.K.V. collected cryo-EM data and together with K.S. carried out data analysis and structure determination. M.V., K.S. and F.N. performed data processing and downstream computational analyses. M.P., K.B. and L.F. assisted with experiments. C.P. and A.S. coordinated and supervised the study. All authors contributed to writing the manuscript.

## Materials and Methods

### Vectors and primers

All vectors and sequences used in this study are listed in **Table S5**. Coding and promoter regions were either PCR-amplified from mESC cDNA or gDNA using Q5 High-Fidelity 2x Master Mix (NEB), obtained as synthesized gene blocks (IDT) or obtained from plasmids (KAT2A: Addgene #63706; OsTIR1(F74G): Addgene #140536, mAID: Addgene #140659); iPCR compatible sequence and splice donor sequence (SD): pFN343; adenovirus splice acceptor sequence (SA)^42^; X^on^-eGFP: Addgene #174659; mODC2^43^: Rex1-d2eGFP plasmid^44^. Inserts were amplified and cloned into target plasmids using Gibson assembly, restriction-ligation cloning or Gateway cloning technology (Invitrogen). Point mutations were introduced by round-the-horn mutagenesis^45^.

Single gRNAs were ordered as overlapping oligonucleotides, annealed and cloned into Lenti-U6-stuffer-EF1a-Cas-T2A-eGFP^46^, Lenti-U6-stuffer-EF1a-Cas-T2A-mCherry^47^ or dual guide pX330A-1x2 vector^48^.

All constructs were verified by Sanger sequencing (in-house) or whole-plasmid sequencing (Eurofins Genomics).

### Cell culture conditions

Mouse ESCs (AN3-12) were cultured in high-glucose DMEM (Capricorn Scientific) supplemented with 13.5% fetal bovine serum (FBS; Sigma-Aldrich), 2 mM L-glutamine (Sigma-Aldrich), 1x penicillin-streptomycin (Sigma-Aldrich), 1x MEM non-essential amino acids (Gibco), 50 µM β-mercaptoethanol (Merck), and recombinant leukemia inhibitory factor (in-house). For virus production, Platinum-E cells (Cell Biolabs) or Lenti-X 293T (Takara) were maintained and transfected according to the manufacturer’s instructions. *Drosophila* S2 cells (Thermo Fisher) were cultured in Schneider’s Drosophila Medium (Gibco) supplemented with 10% heat-inactivated FBS (Sigma-Aldrich). Mammalian cells were maintained at 37 °C with 5% CO_2_, whereas S2 cells were maintained at 27 °C with 0.4% CO_2_. All cell lines were routinely tested for mycoplasma contamination.

### Maintenance of haploid cells

Haploid mESCs were maintained by routine enrichment of 1n population using FACS based on genome content staining using Hoechst 33342 (Sigma B2261) as described in^42^.

### Cell line generation

All used cell lines were derived from haploid AN3-12 mESCs with a stably integrated recombination-exchange-compatible locus in chromosome 15^17^.

### PiggyBac cell line generation

To generate mESCs carrying a doxycycline (Dox)-inducible target gene, a PiggyBac transposon system was used^49^. Target-gene constructs were introduced downstream of a 3xFLAG-NLS-eGFP under the control of Dox-inducible promoter. The integration cassette also contained the rtTA activator and a puromycin resistance gene.

Parental mESCs for the degron screens and KAT2A degron cell lines were generated by random integration of EF1a-OsTIR1(F74G)-IRES-G418 via PiggyBac system^49^ and clonal selection.

5 × 10ª cells were electroporated using a MaxCyte STX device (GOC-1, Opt5 program) with 5 µg plasmid encoding the PiggyBac transposase and 5 µg plasmid containing the expression cassette (see **Table S5** for details). One day after electroporation, selection was started using 1 µg/ml puromycin (InvivoGen). After 5 days of continuous selection, the stable polyclonal cell line was used for downstream experiments.

### Reporter cell line generation

Reporter cell lines were generated by electroporating 2.5 × 10^6^ parental cells with 5 µg FRT/F3-flanked reporter plasmid and 2.5 µg Flp recombinase-expression plasmid using a MaxCyte STX device (GOC-1, Opt5 program). Cells were sorted by FACS for loss or gain of GFP/mCherry (BD FACSAria III or IIu), and clonal populations were established. Clones were characterized by site-specific PCR and flow cytometry. The reporter constructs consist of 7×TetO sites followed by a promoter and X^on^-eGFP or mNeonGreen-mODC2 (dNG, see **Table S5** for details). Induction of X^on^-reporters was tested by treating the cells with 500 nM LMI070 for 0, 2, 4, 6, 8, 10 or 24 h and measuring the eGFP fluorescence using iQue analyser. Reduction of dNG signal after transcriptional inhibition was measured at 0, 2, 4, 8, 12, 24 and 26 h treatment with 1 µM triptolide using iQue analyser. The dynamics of X^on^-eGFP and dNG reporters were measured in 3 independent clonal cell lines for each reporter with 2 technical replicates. Dynamic range was calculated as a ratio of mean fluorescence intensity at timepoint with maximum and minimum signal.

### mAID tagged cell line generation

Parental mESCs for PPRC1-mAID were previously generated by insertion of mCherry-P2A-OsTIR1 into both alleles of chromosome 15 via Flp-mediated recombination^12^. KAT2A-mAID cells were generated from haploid mESCs expressing OsTIR1(F74G) described above.

To generate C-terminally mAID-tagged PPRC1 and KAT2A mESCs, 5 × 10^6^ cells were electroporated with 10 µg of a plasmid encoding Cas9 and a guide RNA targeting the PPRC1 or KAT2A locus (**Table S5**) together with 5 µg of a donor plasmid containing a (GGGS)_3_-mAID-V5-P2A-blasticidin cassette flanked by 20 bp microhomology arms to facilitate knock-in via microhomology-mediated end joining^48^. Electroporation was performed using a MaxCyte STX device (GOC-1, Opt5 program). Two days after electroporation, selection was started using 10 µg/ml blasticidin (ant-bl-10p, InvivoGen). Individual clones were genotyped and auxin-dependent protein depletion was confirmed by mass spectrometry (MS) after treatment with 500 µM indole-3-acetic acid (IAA; I5148-2G Merck) or 100 µM 5-Phenyl-indole-3-acetic acid (5-Ph-IAA, HY-134653, MedChemExpress) for 3 h or 6 h respectively.

### Kat2b deletion using CRISPR

KAT2A-mAID, Kat2b^-^/^-^ cell lines were generated by electroporating 2.5 × 10^6^ KAT2A-mAID cells with 3.5 µg U6-sgRNA1-EF1a-Cas-P2a-mCherry and 3.5 µg U6-sgRNA1-EF1a-Cas-P2a-eGFP plasmids using a MaxCyte STX device (GOC-1, Opt5 program). Cells were sorted by FACS for gain of mCherry and GFP expression one day later using BD FACSAria III or IIu. Single clones were derived and homozygous deletion of the Kat2b coding sequence was validated by site-specific PCR and Sanger sequencing.

### Lentivirus production

Lentiviruses were produced by plating 10 × 10^6^ of Lenti-X 293T (Takara) cells on a 15 cm dish 24 h prior to transfection. Lenti-X 293T cells were transfected with 10 µg of transfer plasmid, 5 µg of Pax2 packaging plasmid, 2.5 µg of VSV-G envelope plasmid and 52.5 µl 1 mg/ml PEI in 2.25 ml DMEM. Medium was changed to 22 ml of mESC culture medium after 16 h. Virus supernatant was collected after 7 and 29 hours. Supernatant was filtered through a 0.45 µm filter and stored at -80 °C.

### Degron-based screening

0.12 M/cm^2^ of haploid mESCs were plated 4 h prior to infection. Cells were infected with 0.625 (intein selection test) or 5 (screens) millilitres of virus supernatant per million cells in the presence of 2.7 µg/ml Polybrene for each construct separately. 240 × 10^6^ cells were infected per sample for the screening, 350 × 10^6^ cells were infected per sample for the Western blot analysis and 200 × 10^6^ cells were infected per sample for the intein selection test. After 24 h, cells were passaged in 0.5 µg/ml Puromycin (ant-pr-1, InvivoGen). Puromycin concentration was increased to 1 µg/ml 24 h later and maintained for the rest of the experiment. Medium was changed every day, and cells were passaged every 2 days. 4 days post-infection, cells were treated with 1 µM 5-Ph-IAA (HY-134653, MedChemExpress) for 3 h before addition of 500 nM LMI070 (HY-19620, MedChemExpress). After 21 h, 5% of cells were taken as an input prior to cell sorting. Cells within the bottom 1–3% of the GFP signal were sorted using an Aria III UV cell sorter (BD Biosciences). Cells were pelleted at 300 g for 5 min and stored at -20 °C before genomic extraction.

### Estimation of MOI

To estimate MOI for each lentiviral transduction, cells were plated in two 9.6 cm^2^ wells at clonal density 24 h after transduction. Puromycin (1 µg/ml, ant-pr-1, InvivoGen) was added to one of the wells and cells were grown at standard conditions for 7 days. Formed colonies in each well were counted and transduction efficiency was calculated as ratio of colonies formed with the puromycin selection over colonies formed without the selection. Multiplicity of infection (MOI) was calculated as -ln(1-F) where F is transduction efficiency of the pLent_PGK-Puro-pA-(SD-mAID-SA)rc_ORF1 lentivirus (**Table S5**) which was used for transduction as a control.

### Inverse PCR

Isolation of genomic DNA and inverse PCR were performed as previously described (ref.^12^). Genomic DNA was digested using NlaIII-HF (NEB) before ring ligation. Custom N2 and first read sequencing primers were used (**Table S5**). Samples were pooled in equimolar ratio and sequenced on Illumina NextSeq2000 PE50 with a custom first read primer.

### PRO-seq

PRO-seq was performed using a parallelized protocol adapted from^27,50^, with two biological replicates per condition. In brief, mESCs were treated with 500 µM IAA (I5148-2G, Merck) for 6 h or left untreated as controls. For each sample, 20 × 10^6^ mESCs were harvested (5 min, 500 *g*, 4 °C) and washed with ice-cold PBS. Spike-in control cells (S2 *Drosophila* cells; 1% of mESCs) were added during the following nuclei permeabilization step.

Cells were resuspended in 20 ml ice-cold permeabilization buffer (10 mM Tris-HCl pH 7.5, 300 mM Sucrose, 10 mM CaCl_2_, 5 mM MgCl_2_, 1 mM EGTA, 0.05% Tween-20, 0.1% NP-40, 0.5 mM DTT, and protease inhibitors). Cells were incubated on ice for 5 min, and nuclei were pelleted (5 min, 1,000 *g*, 4 °C), washed twice, and then resuspended in storage buffer (10 mM Tris-HCl pH 8.0, 25% Glycerol, 5 mM MgCl_2_, 0.1 mM EDTA, 5 mM DTT).

Nuclear run-on (NRO) reactions were initiated by mixing 10 × 10^6^ nuclei with 100 µl of 2x NRO mix (10 mM Tris-HCl pH 8.0, 5 mM MgCl_2_, 300 mM KCl, 1 mM DTT, 1%

Sarkosyl, 0.25 mM ATP/GTP, 0.05 mM Biotin-11-CTP/UTP, 0.8 U/µl Murine RNase Inhibitor) and incubated for 3 min at 37 °C. Reactions were stopped by adding 500 µl TRIzol LS (Invitrogen). RNA was extracted using chloroform separation and ethanol precipitation, and the resulting pellet was resuspended in 50 µl of water.

RNA was hydrolysed with 5 µl of 1 M NaOH on ice for 15 min, neutralized with 25 µl of 1 M Tris-HCl pH 6.8, and purified using a P-30 column (Bio-Rad). Biotinylated RNA was enriched using 50 µl Streptavidin M-280 Dynabeads (20 min; Thermo Fisher), washed twice with high-salt buffer (50 mM Tris-HCl pH 7.4, 2 M NaCl, 0.5% Triton X-100), twice with binding buffer (10 mM Tris-HCl pH 7.4, 300 mM NaCl, 0.1% Triton X-100), and once with low-salt buffer (5 mM Tris-HCl pH 7.4, 0.1% Triton X-100).

RNA was extracted with TRIzol, purified with Direct-zol kit (Zymo), and eluted into 5 µl 3’ RNA adapter (Rev3, 1:8 dilution, 10-nt UMI) solution. The 3’ adapter was ligated overnight at 16 °C with T4 RNA Ligase I (NEB; 50% PEG), then RNA was rebound to streptavidin beads. All subsequent enzymatic steps were performed on-bead. The 5’ cap was removed with tobacco acid pyrophosphatase (TAP) for 1 h at 37 °C, the 5’ ends were phosphorylated with T4 polynucleotide kinase (T4 PNK) for 1 h at 37 °C. The 5’ RNA adapter (Rev5) was ligated for 4 h at room temperature using T4 RNA Ligase I. RNA was washed, eluted with TRIzol, and purified with Direct-zol kit (Zymo), eluting in 10.5 µl water.

RNA libraries were reverse transcribed with SuperScript III (RP1 primer), and the resulting cDNA was amplified with KAPA HiFi HotStart kit (RP1 reverse primer, RPI index forward primer). Amplification was monitored by qPCR and stopped in exponential phase. PCR products were purified with 1.4× AMPure XP beads, quantified, and sequenced.

### ChIP-seq

PPRC1 ChIP-seq was performed as described in^27^ with two biological replicates. In brief, 500 × 10^6^ PPRC1-mAID tagged mESCs were harvested and washed once with 1x PBS. For inhibitor or RNase treatment experiments: 100 × 10^6^ PPRC1-mAID tagged mES cells were harvested per condition. For inhibitor treatments, cells were treated with 1 µM triptolide or 1 µM flavopiridol for 45 min before harvesting. For RNaseA treatment, 5 µl RNase A (10mg/ml; Thermo Fisher) was added to crosslinked and sheared chromatin for 30 min at 37 °C.

Cells were resuspended in 1x PBS and crosslinked with 1.1% (v/v) formaldehyde (Sigma) for 10 min at room temperature with rotation. Crosslinking was quenched by adding glycine to a final concentration of 125 mM, followed by incubation for 5 min at 4 °C. Cells were collected by centrifugation (5 min, 1,200 g, 4 °C).

For nuclei preparation, cell pellets were resuspended in CiA NP-Rinse 1 buffer (50 mM HEPES pH 8.0, 140 mM NaCl, 1 mM EDTA, 10% glycerol, 0.5% NP-40, 0.25% Triton X-100) supplemented with 1x cOmplete EDTA-free protease inhibitor cocktail (Roche) and incubated on ice for 10 min. Nuclei were collected by centrifugation (5 min, 1,200 g, 4 °C), resuspended in CiA NP-Rinse 2 buffer (10 mM Tris pH 8.0, 200 mM NaCl, 1 mM EDTA, 0.5 mM EGTA) supplemented with 1x cOmplete EDTA-free protease inhibitor cocktail (Roche). Nuclei were collected again by centrifugation (5 min, 1,200 g, 4 °C) and the resulting pellet was washed gently twice with CiA Covaris Shearing Buffer (10 mM Tris-HCl pH 8.0, 1 mM EDTA, 0.1% SDS) supplemented with 1x cOmplete EDTA-free protease inhibitor cocktail (Roche). Finally, nuclei were resuspended in 2.7 ml ice-cold CiA Covaris Shearing Buffer.

Chromatin was sheared using a Covaris E220 (duty factor 5%, PiP 140 W, Cycles/burst (CPB) 200) operating at 4 °C. Insoluble debris was removed by centrifugation (15 min, 20,000 g, 4 °C).

To generate input samples, 1 % of total sheared chromatin was used. Input samples were treated with RNase A (Thermo Fisher) for 30 min at 37 °C, then digested with Proteinase K (in-house) for 2.5 h at 55 °C, followed by overnight incubation at 65 °C to reverse crosslinking. DNA was extracted using phenol:chloroform:isoamylalcohol method followed by isopropanol precipitation. The resulting pellet was resuspended in 25 µl 1xTE (10 mM Tris-HCl pH 8.0, 0.1 mM EDTA). Shearing efficiency was assessed by agarose gel electrophoresis.

For pre-clearing, chromatin was incubated with control agarose beads (Pierce) for 1 h at 4 °C with overhead shaking. For immunoprecipitation, chromatin in 5 ml 1x IP buffer (50 mM HEPES pH 7.5, 150 mM NaCl, 1 mM EDTA, 1% Triton X-100, 0.1% DOC, 0.1% SDS) was incubated with the respective antibody (2 µg mouse anti-V5 [Thermo Fisher, R960-25]) overnight at 4 °C with overhead shaking. In parallel, 20 µl protein G dynabeads (Thermo Fisher) per sample were washed 3 times with blocking solution (1 mg/ml BSA in 1x PBS) and incubated overnight at 4 °C with rotation.

The next day, 20 µl beads were added to each sample and incubated for at least 6 h at 4 °C with rotation. Beads were collected on a magnetic rack and washed 5 times with 1x IP buffer, 3 times with DOC buffer (10 mM Tris pH 8.0, 250 mM LiCl, 1 mM EDTA, 0.5% NP-40, 0.5% sodium deoxycholate) and once with 1x TE containing 50 mM NaCl.

Chromatin was eluted from the beads in two steps using a total volume of 300 µl elution buffer (100 mM NaHCO_3_, 1% SDS), each elution was performed for 20 min at 65 °C. Eluates were treated with RNase A (Thermo Fisher) for 30 min at 37 °C, digested with Proteinase K (in-house) for 2.5 h at 55 °C, then incubated overnight at 65 °C to reverse crosslinking. DNA was extracted using phenol:chloroform:isoamylalcohol method followed by isopropanol precipitation. Pellets were resuspended in 50 µl 1x TE. Purified DNA was used immediately for library preparation using the NEBNext Ultra II DNA Library Prep Kit (no size selection) and sequenced.

### CUT&RUN

CUT&RUN was performed in two biological replicates of 1 × 10^6^ cells each, following the EpiCypher CUTANA v2.1 protocol with modifications^51^. All steps were performed in 8-strip PCR tubes. Endogenously V5-mAID-tagged KAT2A mESCs carrying Dox-inducible rescue constructs were used. Rescue constructs were induced for 24 hours by adding Dox (0.05 µg/ml) to the medium. To rapidly deplete endogenous KAT2A, 1 µM 5-Ph-IAA (Merck) was added 3 hours before harvesting.

For each sample, cells were harvested (500 *g*, 3 min) and washed twice with 100 µl Wash Buffer (20 mM HEPES-NaOH pH 7.5, 150 mM NaCl, 0.5 mM Spermidine) supplemented with 1x cOmplete EDTA-free protease inhibitor cocktail (Roche). The washed cells were then resuspended in 100 µl Wash Buffer.

Concanavalin A (ConA) conjugated beads (EpiCypher; 10.5 µl/reaction) were activated by washing twice in 100 µl cold Bead Activation Buffer (20 mM HEPES-KOH pH 7.9, 10 mM KCl, 1 mM CaCl_2_, 1 mM MnCl_2_), then resuspended in 10.5 µl/reaction of the same buffer. Washed cells were mixed with 10 µl activated ConA beads and incubated for 10 min at room temperature. Cell-bead complexes were collected on a magnetic rack, resuspended in 100 µl cold Antibody Buffer (Wash Buffer supplemented with 0.0025% (w/v) Digitonin, 2 mM EDTA), and incubated overnight at 4 °C with 1 µl antibody (mouse anti-V5 [Thermo Fisher, R960-25] or rabbit anti-GFP [Thermo Fisher, A-11122]).

The next day, samples were collected on a magnetic rack, washed twice with 200 µl cold Digitonin Buffer (Wash Buffer supplemented with 0.0025% (w/v) Digitonin), resuspended in 150 µl Digitonin Buffer, and incubated for 10 min at room temperature with 3.5 µl pAG-MNase (30 µg/ml). Samples were then washed twice with 200 µl cold Digitonin Buffer and resuspended in 50 µl of the same buffer.

For digestion, tubes were chilled on ice, 1 µl 100 mM CaCl_2_ was added, and samples were incubated for 2 h at 4 °C on a nutator. Digestion was stopped with 33 µl STOP Buffer (340 mM NaCl, 20 mM EDTA, 4 mM EGTA, 50 µg/ml RNase A, 50 µg/ml Glycogen). Samples were incubated 10 min at 37 °C to release DNA. After beads were pelleted on a magnetic rack, the supernatant was collected. DNA was purified with NEB Monarch PCR & DNA Cleanup Kit, eluted in 12 µl Elution Buffer. Purified DNA was used immediately for library preparation using the NEBNext Ultra II DNA Library Prep Kit (no size selection) and sequenced.

### Immunoprecipitation followed by mass spectrometry

For immunoprecipitation followed by mass spectrometry (IP-MS), mESCs with Dox-inducible expression of target constructs were used including PPRC1 wt, PPRC1 ΔAD, and an eGFP negative control, each bearing an N-terminal 3xFLAG-NLS-eGFP tag. Transgene expression was induced for 24 h by adding doxycycline (Dox) to the culture medium at a final concentration of 1 µg/ml. Three hours before harvesting, IAA (Merck) was added to a final concentration of 500 µM to induce the degradation of endogenously mAID-tagged PPRC1.

For each replicate, approximately 750 × 10^6^ cells were harvested and washed once with 1x PBS. Nuclei were isolated by resuspending cells in swelling buffer (10 mM Tris-HCl pH 7.5, 2 mM MgCl_2_, 3 mM CaCl_2_) supplemented with 1x cOmplete EDTA-free protease inhibitor cocktail (Roche), followed by incubation on ice for 10 min. Cells were pelleted (5 min, 500 *g*, 4 °C), the supernatant was removed, and the pellets were resuspended in GRO lysis buffer (10 mM Tris-HCl pH 7.5, 2 mM MgCl_2_, 3 mM CaCl_2_, 0.5% NP-40, 10% glycerol) supplemented with 1x cOmplete EDTA-free protease inhibitor cocktail (Roche). The suspension was incubated at 4 °C with rotation for 30 min. Nuclei were collected (5 min, 700 *g*, 4 °C), resuspended in NET buffer (50 mM Tris-HCl pH 7.5, 150 mM NaCl, 0.1% Triton X-100, 10% glycerol) supplemented with 1x cOmplete EDTA-free protease inhibitor cocktail (Roche) and Benzonase (50 U/ml) and lysed by sonication (45 s, 40% output). Insoluble fragments were precipitated by centrifugation (15 min, 20,000 g, 4 °C). Supernatants were incubated with 10 µl anti-FLAG M2 Magnetic Beads (Merck), pre-equilibrated in NET buffer, overnight at 4 °C rotating.

Beads were collected on a magnetic rack, washed four times with NET buffer and four times with NET buffer lacking detergents and protease inhibitors (50 mM Tris-HCl pH 7.5, 150 mM NaCl, 10% glycerol). After the final wash, residual buffer was removed, and the beads were snap-frozen in liquid nitrogen. Bound proteins were analysed by mass spectrometry starting from an on-bead digest.

Beads were resuspended in 40µl of 100 mM ammonium bicarbonate (ABC), supplemented with 400 ng of lysyl endopeptidase (Lys-C, Fujifilm Wako Pure Chemical Corporation) and incubated for 4 hours at 37°C. The supernatant was transferred to a fresh tube and reduced with 2 mM Tris 2-carboxyethyl phosphine hydrochloride (TCEP, Sigma) for 30 minutes at 60°C and alkylated in 8 mM S-methyl methanethiosulfonate (MMTS, Fluka) for 30 min at room temp protected from light.

Subsequently, the sample was digested with 400 ng Trypsin (Trypsin Gold, Promega) at 37°C overnight. The digest was acidified by addition of 10 µl of 10% trifluoroacetic acid (TFA, Pierce). A similar aliquot of each sample was analysed by LC-MS/MS. The nano HPLC system Vanquish *Neo* UHPLC-System (Thermo Scientific) was coupled to an Orbitrap Exploris 480 mass spectrometer equipped with a FAIMS pro interface and a Nanospray Flex ion source (all parts Thermo Scientific). Peptides were loaded onto a trap column (PepMap Acclaim C18, 5 mm × 300 µm ID, 5 µm particle size, 100 Å pore size, Thermo Scientific) at a flow rate of 25 µl/min using 0.1% TFA as mobile phase. After 5 minutes, the trap column was switched in line with the analytical column (PepMap Acclaim C18, 500 mm × 75 µm ID, 2 µm particles, 100 Å, Thermo Scientific) or to Aurora Ultimate (25 cm × 75 µm ID, 1.7 µm C18, IonOpticks). Peptides were eluted using a flow rate of 230 nl/min or 300 nl/min, starting with the mobile phases 98% A (0.1% formic acid in water) and 2% B (80% acetonitrile, 0.1% formic acid) and linearly increasing to 35% B over the next 120 minutes, followed by an increase to 95% B in 1 min, a 6-min hold at 95% B and ramping down in 2 min to the starting conditions.

The Orbitrap Exploris 480 mass spectrometer was operated in data-dependent mode (DDA), performing a full scan (m/z range 350-1200, resolution 60,000, normalized AGC target 300%) at 3 different compensation voltages (CV -45, -60, -75), followed each by MS/MS scans of the most abundant ions for a cycle time of 0.9 seconds for all CVs. MS/MS spectra were acquired using HCD collision energy of 30%, isolation width of 1.2 m/z, orbitrap resolution of 30,000, normalized AGC target 200%, minimum intensity of 25,000 and maximum injection time of 100 ms. Precursor ions selected for fragmentation (including charge state 2-6) were excluded for 45 s. The monoisotopic precursor selection filter and exclude isotopes feature were enabled.

Data Processing Protocol:

For peptide identification from DDA data, the RAW-files were loaded into Proteome Discoverer (version 2.5.0.400, Thermo Scientific). All MS/MS spectra were searched using MSAmanda version 2.0.0.19924^52^. The peptide and fragment mass tolerance was set to ±10 ppm, the maximum number of missed cleavages was set to 2, using tryptic enzymatic specificity without proline restriction. Peptide and protein identification was performed in two steps. For an initial search the RAW-files were searched against the Uniprot reference database for mouse, supplemented with common contaminants and sequences of tagged proteins of interest using beta-methylthiolation on cysteine as a fixed modification. The result was filtered to 1% FDR on protein level using the Percolator algorithm^53^ integrated in Proteome Discoverer. A sub-database of proteins identified in this search was generated for further processing. For the second search, the RAW-files were searched against the created sub-database using the same settings and considering modifications. The localization of the post-translational modification sites within the peptides was performed with the tool ptmRS, based on the tool phosphoRS^54^. Additionally, an Amanda score cut-off of at least 150 was applied. Proteins were filtered to be identified by a minimum of 2 PSMs in at least 1 sample. Protein areas have been computed in IMP-apQuant^55^ by summing up unique and razor peptides. Resulting protein areas were normalized using iBAQ^56^ and sum normalization was applied for normalization between samples. Match-between-runs (MBR) was applied for peptides with high-confidence peak area that were identified by MS/MS spectra in at least one run. Proteins were filtered to be identified by a minimum of 3 quantified peptides.

### Sample preparation and mass spectrometry

Wild type cells (AN3-12) or endogenously tagged mESCs (PPRC1-mAID, KAT2A-mAID with a KAT2B knockout) were grown under normal growth conditions. Samples (0.5 × 10^6^ cells in triplicates for each condition) for mass spectrometry analysis were prepared using the iST kit (PreOmics GmbH), according to the manufacturer’s instructions.

LC-MS/MS and Data independent analysis (DIA) for PPRC1:

The nano HPLC system used was a Vanquish Neo nano system (Thermo Scientific) equipped with a nano-electrospray source (CaptiveSpray source, Bruker Daltonics), coupled to a timsTOF HT mass spectrometer (Bruker Daltonics).

Peptide samples were injected on a pre-column (PepMap C18, 5 mm × 300 µm × 5 µm, 100 Å pore size, Thermo Scientific) with 2% ACN/water (v/v) containing 0.1% TFA at a flow rate of 10 µL/min for 10 min. Peptides were then separated on the 25 cm Aurora ULTIMATE series HPLC column equipped with emitter (CSI, 25 cm × 75 µm ID, 1.7 µm C18, IonOpticks) operating at 50 °C controlled by the Column Oven PRSO-V1-BR (Sonation), using UltiMate 3000 (Thermo Scientific Dionex). The analytical column flow was set to 300 nL/min and the mobile phases water/0.1% FA and 80%ACN/0.08% FA (A and B, respectively) were applied in the linear gradients starting from 2% B: 2%-10% B in 10 min, 10%-24% B in 35 min, 24%-35% B in 15 min, 35%-95% B in 1 min, 95% for 5 min, and finally the column was equilibrated in 2% B for next 10 min (all % values are v/v; Water and ACN solvents were purchased from Thermo Scientific at LC-MS grade).

The LC systems were coupled with TIMS quadrupole time-of-flight mass spectrometer (timsTOF HT, Bruker Daltonics) and samples were measured in dia-PASEF mode. The CaptiveSpray source parameters were: 1600 V of capillary voltage, 3.0 L/min of dry gas, and 180 °C of dry temperature. MS data was acquired in the MS scan mode, using positive polarity, 100-1700 m/z range, mobility range was set up from 0.64-1.42 V. s/cm2. Ramp time was set to 100 ms and estimated cycle time was 0.95 s. Collision energy was 27eV at 1/k0 0.85 V. s/cm2, and 45 eV at 1/k0 1.3 V. s/cm2. Automatic calibration of ion mobility was set on. The timsTOF HT was operated in DIA mode where 1 MS1 scan was followed by 8 DIA-PASEF ramps.

DIA data was analysed in Spectronaut 18.5^57^ (Biognosys). Trypsin/P was specified as a proteolytic enzyme and up to 2 missed cleavages were allowed in the Pulsar directDIA+ search. Dynamic mass tolerance was applied for the TOF calibration and main search. The search was performed against the mouse UniProt database with common contaminants. Here, Carbamidomethylation of cysteine was searched as fixed modification, whereas oxidation of methionine and acetylation at protein N-termini were defined as variable modifications. Peptides with a length between 7 and 52 amino acids were considered and results were filtered for 1% FDR at the peptide spectrum match (PSM), Peptide and Protein Group Level. Quantification was performed as specified in Biognosys BGS Factory Default settings, grouping Peptides by Stripped Sequence and performing protein inference using IDPicker. Cross-Run Normalization in Spectronaut was deactivated due to subsequent mode normalization. Spectronaut results were exported using Pivot Reports on the Protein and Peptide level and converted to Microsoft Excel files using our in-house software MS2Go (https://ms.imp.ac.at/?action=ms2go). For DIA data MS2Go utilizes the python library msReport (developed at the Max Perutz Labs Proteomics Facility) for data processing. Abundances were normalized by the mode of protein ratios in msReport and missing values were imputed with values obtained from a log-normal distribution with a mean of 30. Statistical significance of differentially expressed proteins was determined using limma^58^.

LC-MS/MS and DIA for KAT2A:

The nano HPLC system Vanquish *Neo* UHPLC-System was coupled to an Orbitrap Astral mass spectrometer, which was equipped with a Nanospray Flex ion source (all parts Thermo Fisher Scientific).

Peptides were loaded onto a trap column (PepMap C18, 5 mm × 300 µm ID, 5 µm particles, 100 Å pore size, Thermo Fisher Scientific) using 0.1% TFA as mobile phase. After loading, the trap column was switched in line with the analytical column (Aurora Ultimate C18 25cm × 75 µm ID, 1.7 µm particles, 120 Å, IonOpticks operated at 50°C). Peptides were eluted using a flow rate of 300 nl/min, starting with the mobile phases 98% A (0.1% formic acid in water) and 2% B (80% acetonitrile, 0.1% formic acid) and linearly increasing to 35% B followed by an increase to 95% B in 1.7 min, a 4-min hold at 95% B, and re-equilibration with 2% B for three column volumes.

The Orbitrap Astral mass spectrometer was operated in data-independent mode, performing a full scan in the Orbitrap every 0.6 s (m/z range 380–980; resolution 240,000; AGC target 1,000,000, maximum injection time 5 ms). MS/MS spectra were acquired in the Astral analyser by isolating 5 Da windows across 380–980 m/z (resulting in 120 scan events per cycle) and fragmenting precursor ions with HCD collision energy of 25% with a maximum injection time of 3 ms or until an AGC target of 30,000 was reached. Fragment ions ranging from 150–2000 m/z were acquired.

DIA data was analysed in Spectronaut 21.0.260609.94842^57^ (Biognosys). Trypsin/P was specified as a proteolytic enzyme and up to 2 missed cleavages were allowed in the Pulsar directDIA+ search. Dynamic mass tolerance was applied for calibration and main search. The search was performed against the mouse UniProt database with common contaminants. Here, Carbamidomethylation of cysteine was searched as fixed modification, whereas oxidation of methionine and acetylation at protein N-termini were defined as variable modifications. Peptides with a length between 7 and 52 amino acids were considered and results were filtered using Spectronaut default filtering criteria (Precursor Qvalue<0.01, Precursor PEP<0.2, Protein Qvalue <0.01 per Experiment and <0.05 per Run, Protein PEP<0.75). Quantification was performed as specified in Biognosys BGS Factory Default settings, grouping Peptides by Stripped Sequence and performing protein inference using IDPicker. Cross-Run Normalization in Spectronaut was deactivated and custom normalization was used instead.

Spectronaut results were exported using Pivot Reports on the Protein and Peptide level and converted to Microsoft Excel files using our in-house software MS2Go (https://ms.imp.ac.at/?action=ms2go). For DIA data MS2Go utilizes the python library msReport (developed at the Max Perutz Labs Proteomics Facility) for data processing. Abundances were normalized across samples by the mode of protein ratios in msReport using all proteins defined in the search except those annotated as contaminants. Missing values were imputed with values obtained from a log-normal distribution with a mean of 100. To compensate for different protein lengths, protein quantities were normalized using iBAQ^56^. Statistical significance of differentially expressed proteins was determined using limma^58^.

### Targeted mass spectrometry analysis of PPRC1 by scheduled Parallel Reaction Monitoring (sPRM)

The nano HPLC system used was a Vanquish Neo nano system coupled with the Orbitrap Exploris 480 mass spectrometer, equipped with a NanoFlex nanospray source (Thermo Fisher Scientific). Peptides were loaded onto a trap column (Thermo Fisher Scientific, PepMap C18, 5 mm × 300 µm ID, 5 µm particles, 100 Å pore size) at a flow rate of 25 µL/min using 0.1% TFA as mobile phase. After 5 min, the trap column was switched in line with the analytical column (DNV; Thermo Fisher Scientific, PepMap C18, 500 mm × 75 µm ID, 2 µm, 100 Å). The analytical column was connected to PepSep sprayer 1 (Bruker) equipped with a 10 µm ID fused silica electrospray emitter with an integrated liquid junction (Bruker, PN 1893527). Electrospray voltage was set to 1.9 kV. Peptides were eluted using a flow rate of 230 nl/min, and a binary 90min gradient, respectively 115 min.

The gradient started with the mobile phases: 98% A (water/formic acid, 99.9/0.1, v/v) and 2% B (water/acetonitrile/formic acid, 19.92/80/0.08, v/v/v), increased to 35% B over the next 90 min, followed by a gradient in 5 min to 90% B, stayed there for 5 min and decreased in 2 min back to the gradient 98% A and 2% B for an equilibration at 30°C.

The Orbitrap Exploris 480 mass spectrometer was operated by a mixed MS method which consisted of one full scan (m/z range 380-1,200; 15,000 resolution; AGC target value 10^6^) followed by the PRM of targeted peptides from an inclusion list (isolation window 0.8 m/z; normalized collision energy (NCE) 34; 30,000 resolution; AGC target value 2e5). The maximum injection time was set to 54 ms for normalization peptides and 800 ms for PPRC1 peptides.

A scheduled PRM method (sPRM) development, data processing and manual evaluation of results were performed in Skyline-daily (64-bit, v26.1.1.097)^59^. Reference proteins for normalization of injection amount were PPIA (Q3TE63), HSP90AA1 (Q3TKG0), GAPDH (Q4VBD1) and ENO1 (P17182). For PPRC1 peptides, the average area was calculated, normalized to the average area of all reference proteins and expressed relative to the value in the control condition sample. Each unique peptide used for relative quantification of the protein of interest had to have at least 3 fragment ions. Mass spectrometry relevant details about all proteins and their specific peptides included in the sPRM method are available in the **Table S5**.

### Cell viability time-course assay

To evaluate the effect of mAID-mediated depletion of tagged proteins on cell viability, 0.01 × 10^6^ mAID-tagged cells and wild type, control mESCs were seeded at a 1:1 ratio with or without 500 µM IAA (Merck).

For rescue experiments, the mESCs carrying Dox-inducible rescue constructs were pre-cultured for 24 hours in either standard medium (uninduced) or medium supplemented with 0.05 µg/ml Dox (induced). 0.01 × 10^6^ mAID-tagged cells carrying Dox-inducible rescue constructs (induced or uninduced) and wild type mES cells were seeded at a 1:1 ratio with or without 500 µM IAA (Merck).

The ratio of mAID-tagged cells to wild type cells was determined daily by flow cytometry (iQue Screener Plus, Sartorius) based on the mCherry expressed in cell lines containing the OsTIR enzyme (see above). Where applicable, GFP levels were also monitored as a readout of rescue construct expression. Data was processed and visualized using R/flowCore (v2.12.2).

### TCT reporter assay

To evaluate the effects of TCT-promoter mutations or mAID-mediated depletion of PPRC1 on reporter expression, 0.01 × 10^6^ reporter mESCs were seeded. Where indicated, cells were treated with 500 µM IAA (Merck) for 12 h. X^on^-mediated eGFP expression was then induced by treatment with 500 nM LMI070 for 24 h. Resulting GFP levels were quantified using flow cytometry (iQue Screener Plus, Sartorius). Data was processed and visualized using Prism (v11).

### Force-recruitment reporter assay

PPRC1 constructs were cloned into a retroviral destination vector containing a PGK promoter controlling the expression of a puromycin-resistance gene, and an N-terminal tag (TetR with NLS, 2x GGGS linker & 3x FLAG)^12^.

Retroviral constructs were packaged in Platinum-E cells (see above). For virus production, 0.8 × 10^6^ Platinum-E cells were seeded 24 h prior to transfection. The transfection mix (in 215 µl high-glucose DMEM): 3.2 µg TetR-candidate plasmid, 1 µg pCMV-Gag-Pol and 9.6 µl PEI was incubated for 20 min, then added to cells. Medium was changed to mES medium after 12 h. Virus-containing supernatant was collected 24 h post-transfection, filtered (0.45 µm), and supplemented with 6 µg/ml polybrene (Sigma).

Reporter cell lines (0.17 × 10^6^ cells per well in a 24-well plate) were transduced with virus, harvested 24 h later, and plated in medium containing 1 µg/ml puromycin (InvivoGen) for selection. After 5 days of selection, reporter expression was analysed using flow cytometry (iQue Screener Plus, Sartorius). Data was processed and visualized using R/flowCore (v2.12.2).

### AlphaFold2 multimer screening

Protein interaction prediction screening was performed using a custom pipeline (HT-ColabFold) based on ColabFold, which utilizes AlphaFold2 Multimer^60^. This pipeline was used to predict interactions between PPRC1’s activation domain and ATAC components. Predictions with an average iPTM score of > 0.5 or a PEAK score of > 0.75 (calculated as: PEAKavg = 1 - (max PAE in relevant quadrants / 31.75)) were considered putative hits and diagnostic plots (PAE plot, pLDDT plot and sequence coverage) as well as the generated models were manually inspected^61^. All structural figures were prepared using UCSF ChimeraX^62^.

### 5’ RACE

To determine the exact TSSs of TCT reporter constructs 5’ rapid amplification of cDNA ends (5’ RACE) was performed. Total RNA was isolated from cells using the RNeasy mini prep kit (Qiagen) according to manufacturer’s instructions. 5 µg of total RNA was dephosphorylated using rSAP (NEB) for 30 min at 37 °C, followed by enzyme inactivation for 5 min at 75 °C. RNA was then decapped using 2.5 U Cap-Clip (cellscript) for 2 h at 37 °C.

Barcoded RNA adapters (see **Table S5**) were ligated to the decapped RNAs (5 µM) in the presence of 1.5 % PEG-8000, RNase inhibitors and T4 RNA ligase for 4h at room temperature. Reverse transcription was performed using SuperScript III (Invitrogen) according to the manufacturer’s instructions using an eGFP-specific reverse transcription primer (GFP-RT).

The first PCR was performed with the 5’ RACE Primer and the outer transcript-specific primer RACE-01-rv, using 2× KAPA Hifi Hot Start Ready Mix (98 °C for 45 s; followed by 35 cycles of 98 °C for 15 s, 70 °C for 15 s, 72 °C for 30 s) with 1 µl of 1:50 diluted cDNA as template. The semi-nested PCR was performed similarly using 1 µl of 1:50 diluted first PCR as template, the 5’ RACE Primer and the inner transcript-specific primer RACE-02-rv using 2× KAPA Hifi Hot Start Ready Mix (98 °C for 45 s; followed by 35 cycles of 98 °C for 15 s, 70 °C for 15 s, 72 °C for 15 s). PCR products were visualized on a 1% agarose gel. Samples were bead purified and subsequently submitted for Oxford Nanopore amplicon sequencing (Plasmidsaurus). Data was processed and visualized using R.

### Positive feedback loop

Reporter constructs with inactive TCT promoters were generated by scrambling the upstream promoter region while the core promoter region remained intact. Scrambled promoters with wt +1C or mutant +1A were introduced in mESCs (see above: reporter cell line generation). To activate these promoters a TetR-FKBP12^F36V^ tag^34^ fused to the PPRC1-AD (residues: 90-370) under the control of a constitutive promoter was introduced by retroviral transduction. Reporter promoters can be switched off by the addition of dTAG-V1 to remove the activator fusion protein and/or Dox to block TetR binding to the TetO operator located upstream of the scrambled promoter sequence. Cells were treated with dTAG-V1 (0.25 µM) and Dox (1 µg/ml) in a time course to switch off reporter promoters, cells were subsequently harvested, washed with 1x PBS, total RNA was extracted and samples were processed as for the 5’ RACE experiments starting with 7.5 µg of total RNA. For adapter ligation a 35nt RNA was used (see **Table S5**). Adapter-ligated RNA was reverse transcribed using SuperScript III (Invitrogen) according to the manufacturer’s instructions using oligo dT.

qPCR reactions were assembled in a total volume of 20 µl, consisting of 10 µl 2x GoTaq qPCR Master Mix (Promega), 1 µl of the respective primer set using junction, TSS-specific protected primers (10 µM; see **Table S5**), 2 µl RT reaction, and 6 µl of nuclease-free water. Relative mRNA levels were calculated using the 2^-ΔΔCT^ method, first normalizing to ActB, then to the untreated cells (0 h).

### Measuring reporter mRNA values

To assess if reporter mRNA stability is influenced by the identity of the respective +1 nucleotide RT-qPCR after transcription inhibition was performed.

Cells were treated with triptolide (100 nM) in a time course to inhibit transcription, cells were subsequently harvested, washed with 1x PBS and total RNA was extracted. 2 µg of total RNA was treated with TURBO DNAse (Invitrogen) and then reverse transcribed using SuperScript III (Invitrogen) using a mixture of random hexamers and oligo dT according to the manufacturer’s instructions.

qPCR reactions were assembled in a total volume of 20 µl, consisting of 10 µl 2x GoTaq qPCR Master Mix (Promega), 1 µl of the respective primer (10 µM; see **Table S5**), 2 µl RT reaction, and 6 µl of nuclease-free water. Relative mRNA leves were calculated using the 2^-ΔΔCT^ method, first normalizing to 7SK RNA, then to the untreated cells (0 h).

### Protein expression in E. coli

The following constructs were expressed in *E. coli* BL21 Star (DE3) cells (Invitrogen): pOPINB+-10His-MBP-3C-MmPPRC1_1497-1644_, pOPINB+-10His-MBP-3C-MmPPRC1_89-166_ wt or L100R/F141R mutant or pOPINB+-10His-3xFLAG-3C-KAT2A_67-378_. Cells were grown at 37 °C in LB medium containing the appropriate antibiotics until OD_600_ of 0.5 was reached. Protein expression was induced by adding 1 mM isopropyl-β-D-thiogalactopyranoside (IPTG), followed by overnight incubation at 20 °C. Cells were harvested by centrifugation (15 min, 4,000 *g*, 4 °C).

### Protein expression in insect cells

The CBC-encoding plasmid was electroporated into DH10EMBacY *E. coli* cells to generate bacmids, which were subsequently transfected into *Spodoptera frugiperda* Sf9 cells to generate a V0 virus. The V0 virus was further amplified in Sf9 cells to yield V1 virus. For protein expression, *Trichoplusia ni* Hi5 cells at a density of 1 × 10^6^ cells/ml were infected with V1 virus and harvested after 3 days by centrifugation.

### Protein purification

All purification steps were performed at 4 °C. Buffers were filtered, degassed and supplemented with 1x cOmplete EDTA-free protease inhibitor cocktail (Roche).

#### CBC

Insect cell pellet expressing 10His-3HA-3C-HsNCBP1:HsNCBP2 was resuspended in Lysis buffer (50 mM HEPES pH 7.9, 300 mM NaCl, 10% glycerol, 1mM DTT), and sonicated (30% amplitude for 2 min and 30 s, pulse 0.4 s ON and 1.5 s OFF). Insoluble material was removed by centrifugation (40,000 rpm for 1 hour) and the supernatant was filtered (0.45 µm). The cleared lysate was applied to a HisTrap HP 5 mL (Cytiva), washed with His A buffer (25 mM HEPES pH 7.9, 300 mM NaCl, 10% Glycerol, 1mM DTT, 30 mM imidazole) and bound proteins were eluted from the column by a linear gradient to His B buffer (25 mM HEPES pH 7.9, 300 mM NaCl, 10% glycerol, 1 mM DTT, 300 mM imidazole). The eluate was diluted to approximately 75 mM salt with Dilution buffer (25 mM HEPES pH 7.9, 10 mM NaCl, 5% glycerol, 1mM DTT), applied to a HiTrap Heparin HP 5 mL (Cytiva), washed with IEX A buffer (25 mM HEPES pH 7.9, 50 mM NaCl, 5% glycerol, 1 mM DTT) and bound proteins were eluted in a linear gradient to IEX B buffer (25 mM HEPES pH 7.9, 2 M NaCl, 5% glycerol, 1 mM DTT). Peak fractions were pooled, concentrated and the complex was further purified using a HiLoad Superdex 200 16/60 pre-equilibrated in GF buffer (25 mM HEPES pH 7.9, 200 mM NaCl, 5% Glycerol, 1 mM DTT). Peak fractions containing pure CBC were concentrated, flash-frozen and stored at -80 °C.

#### PPRC1-C

Bacterial cell pellet expressing 10His-MBP-3C-MmPPRC1_1497-1644_ was resuspended in Lysis buffer 2 (25 mM HEPES pH 7.9, 500 mM NaCl, 5% Glycerol, 20 mM imidazole, 1 mM DTT), sonicated (60% amplitude for 2 min and 30 s, pulse 1 s ON and 1 s OFF), insoluble material was removed by centrifugation (18000 rpm for 30 minutes) subsequently the supernatant was filtered (0.45 µm). The cleared lysate was applied to a HisTrap HP 5 mL (Cytiva), washed with His A buffer 2 (25 mM HEPES pH 7.9, 500 mM NaCl, 5% Glycerol, 20 mM imidazole, 1 mM DTT) and bound proteins were eluted from the column by a linear gradient to His B buffer (25 mM HEPES pH 7.9, 500 mM NaCl, 5% Glycerol, 500 mM imidazole, 1 mM DTT). The eluate was diluted to approximately 100 mM salt with QA buffer (25 mM HEPES pH 7.9, 5% Glycerol, 1 mM DTT), applied to a HiTrap Q HP 5 mL (Cytiva), washed with QA/QB buffer (25 mM HEPES pH 7.9, 2 M NaCl, 5% Glycerol, 1 mM DTT) at a 95:5 ratio (100 mM NaCl) and bound proteins were eluted in a linear gradient to 50% QB buffer (1 M NaCl). Peak fractions were pooled, concentrated and the protein was further purified using a HiLoad Superdex 75 16/300 pre-equilibrated in GF buffer 2 (25 mM HEPES pH 7.9, 400 mM NaCl, 5% Glycerol, 1 mM DTT). Peak fractions containing pure PPRC1-C were concentrated, flash-frozen and stored at -80 °C.

#### PPRC1-AD

Bacterial cell pellets expressing 10His-MBP-3C-MmPPRC1_89-166_ wt or L100R, F141R double mutant were resuspended in Lysis buffer 2 (25 mM HEPES pH 7.9, 500 mM NaCl, 5% glycerol, 20 mM imidazole, 1 mM DTT), sonicated (60% amplitude for 2 min and 30 s, pulse 1 s ON and 1 s OFF), insoluble material was removed by centrifugation (18,000 rpm for 30 minutes) subsequently the supernatant was filtered (0.45 µm). The cleared lysate was applied to a HisTrap HP 5 mL (Cytiva), washed with His A buffer 2 (25 mM HEPES pH 7.9, 500 mM NaCl, 5% glycerol, 20 mM imidazole, 1 mM DTT) and bound proteins were eluted from the column by a linear gradient to His B buffer (25 mM HEPES pH 7.9, 500 mM NaCl, 5% glycerol, 500 mM imidazole, 1 mM DTT). The eluate was diluted to approximately 100 mM salt with QA buffer (25 mM HEPES pH 7.9, 5% glycerol, 1 mM DTT), applied to a HiTrap Q HP 5 mL (Cytiva), washed with QA/QB buffer (25 mM HEPES pH 7.9, 2 M NaCl, 5% glycerol, 1 mM DTT) at a 95:5 ratio (100 mM NaCl) and bound proteins were eluted in a linear gradient to 50% QB buffer (1 M NaCl). Peak fractions were pooled, concentrated and the protein was further purified using a HiLoad Superdex 75 16/300 pre-equilibrated in GF buffer (25 mM HEPES pH 7.9, 200 mM NaCl, 5% glycerol, 1 mM DTT). Peak fractions containing pure PPRC1-AD were concentrated, flash-frozen and stored at -80 °C.

#### KAT2A-N

Bacterial cell pellet expressing 10His-3xFLAG-3C-KAT2A_67-378_ was resuspended in Lysis buffer 2 (25 mM HEPES pH 7.9, 500 mM NaCl, 5% glycerol, 20 mM imidazole, 1 mM DTT), sonicated (60% amplitude for 2 min and 30 s, pulse 1 s ON and 1 s OFF), insoluble material was removed by centrifugation (18,000 rpm for 30 minutes) subsequently the supernatant was filtered (0.45 µm). The cleared lysate was applied to a HisTrap HP 5 mL (Cytiva), washed with His A buffer 2 (25 mM HEPES pH 7.9, 500 mM NaCl, 5% glycerol, 20 mM imidazole, 1 mM DTT) and bound proteins were eluted from the column by a linear gradient to His B buffer (25 mM HEPES pH 7.9, 500 mM NaCl, 5% glycerol, 500 mM imidazole, 1 mM DTT). The eluate was diluted to approximately 100 mM salt with QA buffer (25 mM HEPES pH 7.9, 5% glycerol, 1 mM DTT), applied to a HiTrap Q HP 5 mL (Cytiva), washed with QA/QB buffer (25 mM HEPES pH 7.9, 2 M NaCl, 5% glycerol, 1 mM DTT) at a 95:5 ratio (100 mM NaCl) and bound proteins were eluted in a linear gradient to 50% QB buffer (1 M NaCl). Peak fractions were pooled, concentrated and the protein was further purified using a HiLoad Superdex 75 16/300 pre-equilibrated in GF buffer (25 mM HEPES pH 7.9, 200 mM NaCl, 5% glycerol, 1 mM DTT). Peak fractions containing pure KAT2A*-*N were concentrated, flash-frozen and stored at -80 °C.

### Cryo-EM sample preparation, data processing and model building

The PPRC1-CBC-TCT RNA complex was reconstituted by mixing 100 µg CBC, 60 µg MBP-PPRC1-C and 6 µg synthetic TCT RNA at a final concentration of ∼15 µM (3 mg/mL) in binding buffer (20 mM HEPES pH 7.9, 100 mM NaCl and 1 mM TCEP) and incubated for 30 minutes at 4 °C.

The sample was diluted sixfold in binding buffer and 4 µL were applied to glow-discharged Quantifoil UltrAuFoil 2/2 200 mesh grids. The sample was vitrified using a Leica GP1 plunge freezer set to 8 °C, 90% humidity, a blotting angle of 180 ° and a blotting time of 1 second.

Data collection:

Data was collected on a Titan Krios G4 equipped with a Falcon 4i direct electron detector (Vienna BioCenter). We collected 4,000 micrographs at a raw pixel size of 0.951 Å/px and a total dose of 40 e^-^/Å^2^ in eer format and a target defocus range of -1 to -2 µm using EPU. The energy filter was set to a width of 10 eV. The C2 aperture was set to 50 µm, while the objective aperture was retracted.

Data processing:

Data was processed in cryosparc v4.7.1. Movies were pre-processed (gain correction, motion correction and CTF estimation) using cryosparc live and the dataset filtered to accept only micrographs with a CTF fit better than 5 Å, maximum in-frame motion of 5 pixels, and a maximum total motion of 20 pixels, yielding 3,545 accepted micrographs. These were denoised using the pre-trained cryosparc micrograph denoiser, and particles were picked using blob picker with particle diameter set to 75 to 125 Å. Picked particles were extracted in a 200 px box Fourier-cropped to 128 px, yielding 1,462,444 particle locations. To generate initial models, these were subjected to 2D classification with the following settings: 200 classes, 40 online EM iterations, 5 final full iterations, and 2 batchsize per class of 200. The best 16 classes (287,019 particles) were used to generate initial models using the high-resolution heterogeneous ab initio reconstruction (HR-HAIR) settings (3 classes, initial resolution 7 Å, maximum resolution 5 Å, Fourier radius step 0.005, initial minibatch size 300, final minibatch size 1,000)^63^. To create decoy maps for classification, we also selected the five worst 2D classes (27,418 particles) and used them to create 3 ab-initio maps using default settings.

The best class from the HR-HAIR and one decoy class were then used as reference for three rounds of heterogeneous refinement against the auto-picked coordinates, followed by one round using the best HR-HAIR class and all three decoy classes, yielding 531,229 particles. To improve PPRC1 density, we performed 3D classification (8 Å initial low-pass filter, ten classes, forced hard classification) and extracted the 311,832 particles from the six best classes without Fourier-cropping in a 200 px box. To further improve PPRC1 density, we performed another round of 3D classification (8 Å initial low-pass filter, 10 classes, forced hard classification) and selected the best 5 classes (256,813 particles). These were refined to 2.79 Å using non-uniform refinement with minimization over per particle scale factors. Finally, we subset these particles by scale factor and subjected the cluster with higher scale factors (120,913 particles) to global CTF refinement, reference-based motion correction and non-uniform refinement, yielding the final 2.6 Å density map. This map was sharpened using model-free sharpening in LocScale 2.41 using a cube size of 32 px and a stride of 16.

Model building and refinement:

We generated an AlphaFold3^24^ model comprising NCBP1, NCBP2, PPRC1 (residues 1497–1644), and an RNA with the sequence GCUUUUA and fitted this into the density map. The model was adjusted using rigid body fitting in ChimeraX followed by manual adjustment in coot and Isolde^64^. The RNA was modified to contain an m^7^G-cap covalently linked to the +1 cytosine. The final model was refined against the LocScale cryo-EM map using PHENIX real_space_refine v2.2-6143 at 2.8 Å with electron scattering factors and five macrocycles of global minimization, local grid search, and individual isotropic ADP refinement, using secondary-structure restraints, target bond and angle r.m.s.d. of 0.01 Å and 1.0°, respectively, and custom restraints maintaining the covalent m^7^G-cap–RNA linkage, yielding excellent geometry and model-to-map fit statistics (**Table S4**).

### In vitro pull-down assays

For in vitro pull-down assays, 40 µg recombinant MBP-tagged PPRC1 constructs were added to equimolar amounts of CBC and a synthetic, capped TCT-derived fluorescein-labelled RNA (Innotope) or to equimolar amounts of KAT2A and amylose beads (NEB) in PD buffer (10 mM HEPES pH 7.9, 200 mM NaCl, 5% glycerol, 2 mM DTT) supplemented with 1x cOmplete EDTA-free protease inhibitor cocktail (Roche) for 1 h at 4 °C with rotation. MBP served as a negative control. Beads were collected by mild centrifugation and washed 3 times with PD buffer. Bound proteins were eluted in PD buffer supplemented with 25 mM maltose, protein sample buffer was added and samples were denatured. Proteins were separated by SDS-PAGE. Binding of synthetic RNA was detected by in-gel fluorescein fluorescence, while interacting proteins were detected by Coomassie staining.

### Western blotting

A total of 3 × 10^6^ mESCs were washed with 1x PBS and were lysed directly in 300 µl 2x protein sample buffer. Lysates were denatured at 95 °C for 5 min. To solubilize chromatin, samples were sonicated using a Bioruptor Pico (Diagenode) for 2 min (30 s sonication followed by 30 s breaks) operating at 4 °C.

Proteins were separated by SDS-PAGE, transferred onto a PVDF membrane and blocked with 5% milk powder in 1x TBS supplemented with 0.3% Tween-20 (1x TBST) followed by an overnight incubation with the primary antibody (mouse anti-V5: Thermo Fisher, R960-25, 1:1,000, mouse anti-FLAG: Sigma, F1804, 1:1,000 or rabbit anti-α-Tubulin: Abcam, ab18251; 1:10,000) diluted in 5% milk powder in 1x TBST at 4 °C. Membranes were washed three times with 1x TBST for 5 min and incubated with an appropriate HRP-conjugated secondary antibody (all horseradish peroxidase (HRP)-conjugated, Cell Signaling Technology): anti-mouse (7076; 1:10,000) or anti-rabbit (7074; 1:10,000) diluted in 5% (w/v) milk powder in 1x TBST for 1 h at room temperature. Membranes were washed three times with 1x TBST for 5 min and were visualized using Clarity ECL substrate (Bio-Rad) on a ChemiDoc (Bio-Rad).

For the Western blot showing V5-mAID tagging, transduced cells after 4-day puromycin selection were treated for 0, 8 or 24 h with 5-Ph-IAA and lysed in RIPA buffer containing protease inhibitor (Roche) and Benzonase (Sigma-Aldrich).

### Bioinformatics analyses

All bioinformatic analyses were performed in R (v4.4.1, https://www.R-project.org/). Genomic coordinate computations were performed using the GenomicRanges (v1.54.1) package. Data was processed using tidyverse (v2.0.0) and data.table (v1.17.0) packages.

### Gene and promoter annotation

All gene and transcript annotations were based on the GRCm38 (mm10) genome build and Ensembl v102 annotation release.

To annotate genomic integrations, introns of protein coding genes were defined as regions between consecutive coding exons and the reading frames were assigned based on the phase of the downstream exon for each transcript.

The annotation of promoters and transcriptional start sites was based on the Eukaryotic Promoter Database (EPDnew; v003)^69^. The missing gene and transcript identifiers were supplemented using Ensembl v102 annotations. EPD promoters with annotations not matching the Ensembl annotations were corrected. For protein coding genes and long non-coding intergenic RNAs not included in EPDnew database, a single TSS was determined by selecting the nucleotide with the highest FANTOM5 CAGE^70^ signal around the annotated transcript start site. The presence of a human TCT motif was determined using the ElemeNT 2023 database^71^.

The annotations for PROseq analysis were generated by selecting single transcripts per gene with the highest maximum count FANTOM5 CAGE^70^ signal. Only protein coding or long intergenic noncoding transcripts were considered. Transcripts were extended by 250 bp in both directions.

### mAID Screen analysis

The adapters were trimmed using Trim Galore (v0.6.11, default settings) and the read 1 sequences were aligned to the mm10 genome with Bowtie2 (v2.5.5, default settings^68^). Reads with mapq < 30 were removed and reads were collapsed per genomic position while counting the number of reads per each genomic position using samtools (v1.23.1^69^). To avoid false integrations stemming from sequencing errors of fragments originating from repetitive regions, overlapping reads with hamming distance < 3 in the first 15 bp from the 5’ end were also collapsed. Each unique integration was annotated relative to Ensembl gene annotations and sense intronic integrations with the frame identical to the downstream coding exon were considered as “in-frame”. Integrations with fewer than 10 reads were discarded.

To evaluate the proportion of tagged genes, protein-coding genes with TPM >1 based on RNA-seq (GSE99971)^46^ were grouped based on the presence of an intron and the number of in-frame intronic integration per gene across all samples was counted.

Proportion of in-frame integration was assessed for samples using SIFT selection. Proportion of antisense, intronic integrations observed in the samples with the classical selection was used as a reference.

For the enrichment analysis, the number of unique, in-frame integrations per gene and per sample was counted. For each reporter, enrichment of each gene in the GFPlow sorted population relative to the unsorted input population was assessed from 2 × 2 contingency tables of the number of unique in-frame integrations in the gene versus all remaining integrations, in the GFP-low and input fractions. Tables were constructed separately for each biological replicate and frame. The common odds ratio (OR) across strata was estimated with the Cochran-Mantel-Haenszel estimator^70^, and its standard error was obtained from the Robins-Breslow-Greenland variance estimator^71^. For genes observed in a single stratum, these reduced to the sample OR and Woolf’s standard error. To obtain finite estimates, a pseudocount of 0.5 was added to every cell of any stratum-level table containing a zero. Significance was tested on the uncorrected counts with a one-sided exact conditional Mantel-Haenszel test^70^ for enrichment, or a one-sided Fisher’s exact test for genes observed in only one stratum. If the exact test could not be computed, the asymptotic Mantel-Haenszel chi-square test^70^ was used. P-values were adjusted for multiple testing within each reporter using the Benjamini-Hochberg procedure^72^, and genes with an adjusted p < 0.01 and log2 OR > 0 were considered hits.

To identify genes whose effect differed between the EF1a and Atp5k promoter reporters, gene-level log2 ORs were compared with a two-sided Wald test. This comparison was restricted to genes with at least 3 in-frame integrations in at least one stratum of either fraction for both reporters. P-values were adjusted using the Benjamini-Hochberg procedure^72^ across genes that were called hits for at least one reporter. Genes with an adjusted p < 0.1 and an absolute difference in log2 ORs ≥ 1 were called promoter specific.

### Gene ontology analysis

Gene Ontology (GO) annotations were retrieved using the Bioconductor packages org.Mm.eg.db (v3.19.1) and AnnotationDbi (v1.66.0). Over-representation of GO terms among down-regulated genes identified by PRO-seq was evaluated using a one-sided exact test against a background of all expressed genes, excluding broad terms with 200 or more members and terms with 10 or fewer members. P-values were adjusted for multiple testing using the Benjamini–Hochberg method.

To assess specific functional pathways, custom gene sets for transcription, translation, mRNA processing, and mRNA capping were constructed by aggregating process-related GO terms and excluding annotated negative regulators. The transcription set included GO:0006366, GO:0045893, GO:0016591, GO:0071339, and GO:0006357, while subtracting GO:0000122, GO:0045892, GO:0045943, and GO:0045945. Translation included GO:0005840, GO:0045727, GO:0006414, GO:0006413, GO:0006415, GO:0030533, and GO:0006418, while subtracting GO:0017148. The mRNA processing category included GO:0006397, GO:0048024, GO:0006406, and GO:0046831, while subtracting GO:0050686, GO:0048025, and GO:0046832. The mRNA capping category comprised GO:0006370, GO:0000339, and GO:0098808, supplemented with Ppargc1a, Ppargc1b, and Pprc1 based on Cho et al. (ref. ^21^). Genes assigned to multiple categories were resolved hierarchically in order of priority: mRNA capping > transcription > mRNA processing > translation. Over-representation of all hits from the two screens (union) and reporter-specific hits in these gene categories was evaluated by a two-sided Fisher’s exact test using genes with at least 3 in-frame integrations in at least one sample as a background set. P-values were corrected for multiple testing using Benjamini–Hochberg method.

### PRO-seq analysis

Before mapping, the reads were demultiplexed based on sample barcodes and the Illumina adapters were trimmed using cutadapt v5.2. Only reads with a length greater than 10 bp were then mapped using Bowtie v1.3.1^27^, initially to the mm10 version of the mouse genome. The mapping allowed for up to two mismatches and reported only the uniquely aligning reads (-m 1 --best --strata). To ensure the counting of unique nascent RNA molecules, reads that mapped to the same genomic location were collapsed based on their UMIs, allowing for up to one mismatch. To generate nucleotide-resolution RNA polymerase II coverage tracks, only the first nucleotide of each read (that is, the 3’ end of nascent transcripts) was considered and the strand orientations were inverted to reflect the transcriptional directionality. A nonredundant CAGE-corrected gene set was used to count the number of UMI-collapsed 1 nt-long mapped PRO-seq reads per gene (Gene annotation section). Only genes with at least 3 UMI counts in at least 2 samples were kept. Differential analysis was performed using DESeq2 (v 1.50.2;^73^) and significantly up- or down-regulated genes were selected using FDR < 0.05, absolute fold change >1.5 threshold. To ensure accurate quantification of transcriptional changes and to potentially detect global effects, spike-in-based normalization was used. The normalization scaling factors were calculated by dividing UMI-collapsed dm3 count by the median across samples.

### CUT&RUN and ChIP-seq analysis

Reads were trimmed using Trim Galore v0.6.11 using default settings and mapped to the mm10 genome using Bowtie2 v2.5.5 with the default settings. Reads with the MAPQ score below 30 were removed using samtools v1.23.1^69^. Peaks were called for each individual replicate, as well as for the combined replicates against their respective control samples, using MACS2 v 2.2.9.1, with the following settings: -f BAMPE -g mm -B --SPMR --keep-dup 1. MACS2-generated BedGraph files that contain normalized coverage were converted into BigWig using rtracklayer v1.70.1. Regions overlapping ENCODE mm10 blacklisted regions v2^74^ were removed. For each experiment, signal was quantified over the union of peaks across replicates and the merged sample for a given protein and Pearson’s cross correlation was calculated on log-transformed values. To identify high-confidence peaks for PPRC1, PPRC1 ChIP-seq peaks were recentred to 1kb around the peak’s summit and a single peak per group of overlapping peaks with the highest MACS2 score was kept. Signal from the merged PPRC1 sample was quantified across the union of all PPRC1 peaks. Peaks were ranked by signal intensity, and a threshold was determined by identifying the inflection point.

## Data availability

All raw sequencing data have been deposited in the Gene Expression Omnibus (GEO) under accession GSE352178. Mass spectrometry datasets have been deposited to the ProteomeXchange Consortium via the PRIDE repository under identifier PXD086337. The coordinates and corresponding cryoEM map have been deposited at the Protein Data Bank (PDB) and Electron Microscopy Data Bank (EMDB) under accession numbers 34YN and EMD-100257, respectively.

## Code availability

All analyses were performed using standard software as detailed in the Methods section. Custom scripts and functions used for the analysis are deposited in https://github.com/MatusV8/Pprc1.

## References

1. Mills, E. W. & Green, R. Ribosomopathies: There’s strength in numbers. Science 358, eaan2755 (2017).

2. Pelletier, J., Thomas, G. & Volarević, S. Ribosome biogenesis in cancer: new players and therapeutic avenues. Nat. Rev. Cancer 18, 51–63 (2018).

3. Parry, T. J. et al. The TCT motif, a key component of an RNA polymerase II transcription system for the translational machinery. Genes Dev. 24, 2013–2018 (2010).

4. Perry, R. P. The architecture of mammalian ribosomal protein promoters. BMC Evol. Biol. 5, 15 (2005).

5. Thoreen, C. C. et al. A unifying model for mTORC1-mediated regulation of mRNA translation. Nature 485, 109–113 (2012).

6. Saxton, R. A. & Sabatini, D. M. mTOR Signaling in Growth, Metabolism, and Disease. Cell 168, 960–976 (2017).

7. Wang, Y.-L. et al. TRF2, but not TBP, mediates the transcription of ribosomal protein genes. Genes Dev. 28, 1550–1555 (2014).

8. Jafari, S. et al. Combinatorial Activation and Repression by Seven Transcription Factors Specify Drosophila Odorant Receptor Expression. PLoS Biol. 10, e1001280 (2012).

9. Carette, J. E. et al. Haploid genetic screens in human cells identify host factors used by pathogens. Science 326, 1231–1235 (2009).

10. Elling, U. & Penninger, J. M. Genome wide functional genetics in haploid cells. FEBS Lett. 588, 2415–2421 (2014).

11. Jarvik, J. W., Adler, S. A., Telmer, C. A., Subramaniam, V. & Lopez, A. J. CD-tagging: a new approach to gene and protein discovery and analysis. BioTechniques 20, 896–904 (1996).

12. Nemčko, F. et al. Proteome-scale tagging and functional screening in mammalian cells by ORFtag. Nat. Methods 21, 1668–1673 (2024).

13. Yesbolatova, A. et al. The auxin-inducible degron 2 technology provides sharp degradation control in yeast, mammalian cells, and mice. Nat. Commun. 11, 5701 (2020).

14. Ohishi, H. et al. STREAMING-tag system reveals spatiotemporal relationships between transcriptional regulatory factors and transcriptional activity. Nat. Commun. 13, 7672 (2022).

15. Stevens, A. J. et al. Design of a Split Intein with Exceptional Protein Splicing Activity. J. Am. Chem. Soc. 138, 2162–2165 (2016).

16. Elling, U. et al. Forward and reverse genetics through derivation of haploid mouse embryonic stem cells. Cell Stem Cell 9, 563–574 (2011).

17. Moussa, H. F. et al. Canonical PRC1 controls sequence-independent propagation of Polycomb-mediated gene silencing. Nat. Commun. 10, 1931 (2019).

18. Monteys, A. M. et al. Regulated control of gene therapies by drug-induced splicing. Nature 596, 291–295 (2021).

19. Vercauteren, K., Pasko, R. A., Gleyzer, N., Marino, V. M. & Scarpulla, R. C. PGC-1-Related Coactivator: Immediate Early Expression and Characterization of a CREB/NRF-1 Binding Domain Associated with Cytochrome *c* Promoter Occupancy and Respiratory Growth. Mol. Cell. Biol. 26, 7409–7419 (2006).

20. Andersson, U. & Scarpulla, R. C. PGC-1-Related Coactivator, a Novel, Serum-Inducible Coactivator of Nuclear Respiratory Factor 1-Dependent Transcription in Mammalian Cells. Mol. Cell. Biol. 21, 3738–3749 (2001).

21. Cho, H. et al. Transcriptional coactivator PGC-1a contains a novel CBP80-binding motif that orchestrates efficient target gene expression. Genes Dev. 32, 555–567 (2018).

22. Nishimura, K., Fukagawa, T., Takisawa, H., Kakimoto, T. & Kanemaki, M. An auxin-based degron system for the rapid depletion of proteins in nonplant cells. Nat. Methods 6, 917–922 (2009).

23. Henriques, T. et al. Stable Pausing by RNA Polymerase II Provides an Opportunity to Target and Integrate Regulatory Signals. Mol. Cell 52, 517–528 (2013).

24. Abramson, J. et al. Accurate structure prediction of biomolecular interactions with AlphaFold 3. Nature 630, 493–500 (2024).

25. Mazza, C., Segref, A., Mattaj, I. W. & Cusack, S. Large-scale induced fit recognition of an m7GpppG cap analogue by the human nuclear cap-binding complex. EMBO J. 21, 5548–5557 (2002).

26. Ptashne, M. & Gann, A. Transcriptional activation by recruitment. Nature 386, 569–577 (1997).

27. Nemčko, F. et al. Activator–promoter compatibility in mammals: a CpG-Island-specific co-activator directly bridges transcription factors to TFIID. Preprint at 10.64898/2025.12.28.696747 (2025).

28. Helmlinger, D. & Tora, L. Sharing the SAGA. Trends Biochem. Sci. 42, 850–861 (2017).

29. Fischer, V. et al. The related coactivator complexes SAGA and ATAC control embryonic stem cell self-renewal through acetyltransferase-independent mechanisms. Cell Rep. 36, 109598 (2021).

30. Arede, L. et al. KAT2A complexes ATAC and SAGA play unique roles in cell maintenance and identity in hematopoiesis and leukemia. Blood Adv. 6, 165–180 (2022).

31. Mi, W. et al. The ZZ-type zinc finger of ZZZ3 modulates the ATAC complex-mediated histone acetylation and gene activation. Nat. Commun. 9, 3759 (2018).

32. Lo Conte, M., et al. Unraveling the impact of ZZZ3 on the mTOR/ribosome pathway in human embryonic stem cells homeostasis. Stem Cell Rep. 19, 729–743 (2024).

33. T. Das, A., Tenenbaum, L. & Berkhout, B. Tet-On Systems For Doxycycline-inducible Gene Expression. Curr. Gene Ther. 16, 156–167 (2016).

34. Nabet, B. et al. The dTAG system for immediate and target-specific protein degradation. Nat. Chem. Biol. 14, 431–441 (2018).

35. Philippe, L., Van Den Elzen, A. M. G., Watson, M. J. & Thoreen, C. C. Global analysis of LARP1 translation targets reveals tunable and dynamic features of 5’ TOP motifs. Proc. Natl. Acad. Sci. 117, 5319–5328 (2020).

36. Lahr, R. M. et al. La-related protein 1 (LARP1) binds the mRNA cap, blocking eIF4F assembly on TOP mRNAs. eLife 6, e24146 (2017).

37. Fonseca, B. D. et al. La-related Protein 1 (LARP1) Represses Terminal Oligopyrimidine (TOP) mRNA Translation Downstream of mTOR Complex 1 (mTORC1). J. Biol. Chem. 290, 15996–16020 (2015).

38. Roeder, R. The role of general initiation factors in transcription by RNA polymerase II. Trends Biochem. Sci. 21, 327–335 (1996).

39. Vercauteren, K., Gleyzer, N. & Scarpulla, R. C. Short Hairpin RNA-mediated Silencing of PRC (PGC-1-related Coactivator) Results in a Severe Respiratory Chain Deficiency Associated with the Proliferation of Aberrant Mitochondria. J. Biol. Chem. 284, 2307–2319 (2009).

40. Serebrenik, Y. V., Sansbury, S. E., Kumar, S. S., Henao-Mejia, J. & Shalem, O. Efficient and flexible tagging of endogenous genes by homology-independent intron targeting. Genome Res. 29, 1322–1328 (2019).

41. Reicher, A., Koren, A. & Kubicek, S. Pooled protein tagging, cellular imaging, and in situ sequencing for monitoring drug action in real time. Genome Res. 30, 1846–1855 (2020).

42. Elling, U. et al. A reversible haploid mouse embryonic stem cell biobank resource for functional genomics. Nature 550, 114–118 (2017).

43. Li, X. et al. Generation of destabilized green fluorescent protein as a transcription reporter. J. Biol. Chem. 273, 34970–34975 (1998).

44. Wray, J. et al. Inhibition of glycogen synthase kinase-3 alleviates Tcf3 repression of the pluripotency network and increases embryonic stem cell resistance to differentiation. Nat. Cell Biol. 13, 838–845 (2011).

45. Liu, H. & Naismith, J. H. An efficient one-step site-directed deletion, insertion, single and multiple-site plasmid mutagenesis protocol. BMC Biotechnol. 8, 91 (2008).

46. Herzog, V. A. et al. Thiol-linked alkylation of RNA to assess expression dynamics. Nat. Methods 14, 1198–1204 (2017).

47. Navalayeu, T. et al. Cellular assembly and functional resilience of the mammalian RNA exosome. EMBO J. 45, 5423–5456 (2026).

48. Sakuma, T., Nakade, S., Sakane, Y., Suzuki, K.-I. T. & Yamamoto, T. MMEJ-assisted gene knock-in using TALENs and CRISPR-Cas9 with the PITCh systems. Nat. Protoc. 11, 118–133 (2016).

49. Yusa, K., Zhou, L., Li, M. A., Bradley, A. & Craig, N. L. A hyperactive *piggyBac* transposase for mammalian applications. Proc. Natl. Acad. Sci. 108, 1531–1536 (2011).

50. Serebreni, L. et al. Functionally distinct promoter classes initiate transcription via different mechanisms reflected in focused versus dispersed initiation patterns. EMBO J. 42, e113519 (2023).

51. Skene, P. J. & Henikoff, S. An efficient targeted nuclease strategy for high-resolution mapping of DNA binding sites. eLife 6, e21856 (2017).

52. Dorfer, V. et al. MS Amanda, a Universal Identification Algorithm Optimized for High Accuracy Tandem Mass Spectra. J. Proteome Res. 13, 3679–3684 (2014).

53. Käll, L., Canterbury, J. D., Weston, J., Noble, W. S. & MacCoss, M. J. Semi-supervised learning for peptide identification from shotgun proteomics datasets. Nat. Methods 4, 923–925 (2007).

54. Taus, T. et al. Universal and Confident Phosphorylation Site Localization Using phosphoRS. J. Proteome Res. 10, 5354–5362 (2011).

55. Doblmann, J. et al. apQuant: Accurate Label-Free Quantification by Quality Filtering. J. Proteome Res. acs.jproteome.8b00113 (2018) doi:10.1021/acs.jproteome.8b00113.

56. Schwanhäusser, B. et al. Global quantification of mammalian gene expression control. Nature 473, 337–342 (2011).

57. Bruderer, R. et al. Extending the Limits of Quantitative Proteome Profiling with Data-Independent Acquisition and Application to Acetaminophen-Treated Three-Dimensional Liver Microtissues. Mol. Cell. Proteomics 14, 1400–1410 (2015).

58. Smyth, G. K. Linear Models and Empirical Bayes Methods for Assessing Differential Expression in Microarray Experiments. Stat. Appl. Genet. Mol. Biol. 3, 1–25 (2004).

59. MacLean, B., et al. Skyline: an open source document editor for creating and analyzing targeted proteomics experiments. Bioinformatics 26, 966–968 (2010).

60. Jumper, J. et al. Highly accurate protein structure prediction with AlphaFold. Nature 596, 583–589 (2021).

61. Hohmann, U. et al. A molecular switch orchestrates the nuclear export of human messenger RNA. 2024.03.24.586400 Preprint at 10.1101/2024.03.24.586400 (2024).

62. Goddard, T. D. et al. UCSF ChimeraX: Meeting modern challenges in visualization and analysis. Protein Sci. Publ. Protein Soc. 27, 14–25 (2018).

63. Kim, K., Li, H. & Clarke, O. B. High-resolution ab initio reconstruction enables cryo-EM structure determination of small particles. Preprint at 10.1101/2025.09.08.674935 (2025).

64. Croll, T. I. *ISOLDE* : a physically realistic environment for model building into low-resolution electron-density maps. Acta Crystallogr. Sect. Struct. Biol. 74, 519–530 (2018).

65. Meylan, P., Dreos, R., Ambrosini, G., Groux, R. & Bucher, P. EPD in 2020: enhanced data visualization and extension to ncRNA promoters. Nucleic Acids Res. gkz1014 (2019) doi:10.1093/nar/gkz1014.

66. FANTOM Consortium and the RIKEN PMI and CLST (DGT) et al. A promoter-level mammalian expression atlas. Nature 507, 462–470 (2014).

67. Adato, O. et al. ElemeNT 2023: an enhanced tool for detection and curation of core promoter elements. Bioinformatics 40, btae110 (2024).

68. Langmead, B. & Salzberg, S. L. Fast gapped-read alignment with Bowtie 2. Nat. Methods 9, 357–359 (2012).

69. Danecek, P. et al. Twelve years of SAMtools and BCFtools. GigaScience 10, giab008 (2021).

70. Mantel, N. & Haenszel, W. Statistical aspects of the analysis of data from retrospective studies of disease. J. Natl. Cancer Inst. 22, 719–748 (1959).

71. Robins, J., Greenland, S. & Breslow, N. E. A general estimator for the variance of the Mantel-Haenszel odds ratio. Am. J. Epidemiol. 124, 719–723 (1986).

72. Benjamini, Y. & Hochberg, Y. Controlling the False Discovery Rate: A Practical and Powerful Approach to Multiple Testing. J. R. Stat. Soc. Ser. B Stat. Methodol. 57, 289–300 (1995).

73. Love, M. I., Huber, W. & Anders, S. Moderated estimation of fold change and dispersion for RNA-seq data with DESeq2. Genome Biol. 15, 550 (2014).

74. Amemiya, H. M., Kundaje, A. & Boyle, A. P. The ENCODE Blacklist: Identification of Problematic Regions of the Genome. Sci. Rep. 9, 9354 (2019).

